# Hippocampal spatial representations during evasion of a mobile predatory threat

**DOI:** 10.64898/2026.11.30.770340

**Authors:** C.F. Angeloni, Y. Yu, A.T. Lai, M.A. MacIver, D.A. Dombeck

## Abstract

The hippocampal spatial code is well studied in appetitive navigation contexts, but little is known about the code during predatory navigation contexts with a mobile, potentially mortal, threat. Here, we developed a foraging-under-threat task (“Oasis”) which enabled large-scale recordings during interactions between mice and a mobile, air-blasting, robot “predator”. Inactivation experiments demonstrated that hippocampus is necessary for efficient goal-directed foraging and predator evasion. Single-unit hippocampal recordings showed that the spatial code of self-location is largely unaffected by the predator. Bayesian decoding established the existence of non-local representations and determined that the non-local representations during immobility were modulated by predator interactions. Finally, we discovered that hippocampus increasingly represents remote locations as predatory threat level increased and as mouse-to-predator-distance decreased. Our results provide a first quantification of hippocampal spatial representations during mobile predatory threat avoidance and suggest that non-local events support adaptive behaviors by representing remote locations when danger is imminent.

## INTRODUCTION

Predator evasion is a fundamental survival behavior that the brain likely evolved to solve^1^. While much is known about the subcortical circuits involved in escape responses to threats^2,3^, it is less clear how the brain supports longer-timescale evasion, where the threat may be far away or out of sight, and the animal may need to consider multiple routes^4^, complicated action sequences^5,6^, or recall previously safe locations^7^ or aversive episodes^8^ to avoid being eaten. We hypothesize that the hippocampus is a prime candidate for these types of navigational computations for several reasons: 1) neuronal populations in hippocampus form a cognitive map of space^9^ (or, more generally, a map of episodic experience^10^), 2) this map can be used to represent goals^11,12^ and remote locations during navigation^13–20^ and, 3) these non-local representations may contribute to spatial decision-making^21–30^. Therefore, we posit that animals may use the hippocampal cognitive map to recall past and/or imagine future actions to guide their navigation decisions in the face of a mobile, imminent threat.

Much of what is known about hippocampal function has been established using appetitive behavioral paradigms^31^, as rodents forage in open spaces^17,32^ or perform reward-based decision-making tasks in mazes^14,18,22,24,33,34^. However, the hippocampus is also known to encode aversive or threatening stimuli. Foundational lesion studies demonstrated that hippocampus is required for the formation of fear memories^35,36^. On behavioral timescales, hippocampal place cells conjunctively encode fearful stimuli and spatial locations^37^ and rapidly remap after the initial introduction of a shock stimulus or predator odor^38–40^. Finally, when restricting a shock stimulus to a specific spatial location on a linear track, the shock zone was preferentially represented during hippocampal non-local events^41^. Taken together, this research demonstrates that the stability and encoding properties of place cells are modulated by threatening stimuli. However, it is unclear how these findings, which used static spatial contexts or auditory stimuli, generalize to a more ethological context, such as predator-prey interactions, where the threat is dynamic in time and space.

More recently, a line of research has begun to interrogate how the hippocampal system encodes predatory threats that activate at specific locations. In many of these studies, a rodent navigates a linear track to receive a food reward but at a particular location, a robotic “predator” surges several inches forward toward the rodent^42,43^. Using this paradigm, the authors found that hippocampal remapping was most prominent in cells whose place fields were near the robot’s location^42,44^, and that cells preferentially remapped to represent the location of the threat^43^. These and other studies also suggest that non-local hippocampal activation is biased towards the predator’s location^43^, depending on the animal’s next action^45^, consistent with previous findings with a spatially-selective fear stimulus^41^. Yet, it remains unknown how the hippocampal spatial code adapts to the ethological condition of a freely moving predatory threat, where the source of danger is not tied to a fixed location but instead changes continuously as the predator pursues the animal. Moreover, whether hippocampal representations dynamically encode the moment-to-moment level of threat and contribute to successful predator evasion remains largely unexplored.

To address these gaps, we developed a novel behavioral paradigm (the “Oasis” task) using our Cellworld system^46^. Mice were trained to forage for hidden water rewards in a large, partially occluded arena while being pursued by a robotic “predator” which emitted a powerful air-blast when in “capture” range of the mouse. Inactivation of the dorsal hippocampus impaired both reward foraging and successful evasion of the robotic predator. We then used single unit recording to quantify place cell firing properties as the mice foraged with no threat (without the robot), with a low threat robot (air-blast disabled), or with a high threat robot (air-blast enabled). These recordings revealed that hippocampus maintains a spatial code of self-location that is largely unaffected by the predatory threat. Using Bayesian position decoding, we discovered that non-local hippocampal representations were most prominent when the mobile predator was nearby and when it was aversive (air-blast enabled). These findings demonstrate that the hippocampus maintains a stable cognitive map in the presence of a predator-like threat and rapidly generates non-local spatial representations when danger is imminent.

## RESULTS

### A foraging-under-threat task that combines broad spatial coverage with experimentally controlled levels of predatory threat

Our first objective was to develop a foraging-under-threat task that combined experimental control of a predatory threat with the high spatial coverage navigation behaviors required to study hippocampal representations. Inspired by previous foraging tasks^17,46,47^, we created the “Oasis” task, a foraging-under-threat task in which mice searched for water rewards (oasis sites) in a large (∼2.3 m across), partially occluded arena while being pursued by a mobile predator robot that delivered a strong, aversive air-blast when within a capture distance of ∼32cm from the mouse (Figure 1a). At the start of each trial only one of several oasis sites was randomly activated, the mouse entered the arena, and was prevented from exiting by an automatic door that closed. While searching for rewards, the mouse was pursued by the predator robot. Once the active oasis was reached and the lick port was triggered, the door opened and the mouse was free to return to the home box (the robot continued to pursue the mouse until it left the arena). Once the mouse exited, the robot stopped its pursuit and moved to a new starting location that could not be seen by the mouse to await the start of the next trial. The next trial was initiated by the mouse nose-poking the home box reward port for a water reward and then entering the arena again (Figure 1b). We trained n=7 mice in this task, and after ∼2 weeks of training the mice completed many trials in single sessions (lasting approx. 45 mins), spending a majority of their time foraging in the arena (in the absence of the robot, mean±STD: 1.0±0.2 rewards/minute, 79.2±17.8 seconds/trial, 74±3 percent of the session spent in the arena; Supplementary Figure 1a-c).

**Figure 1.**
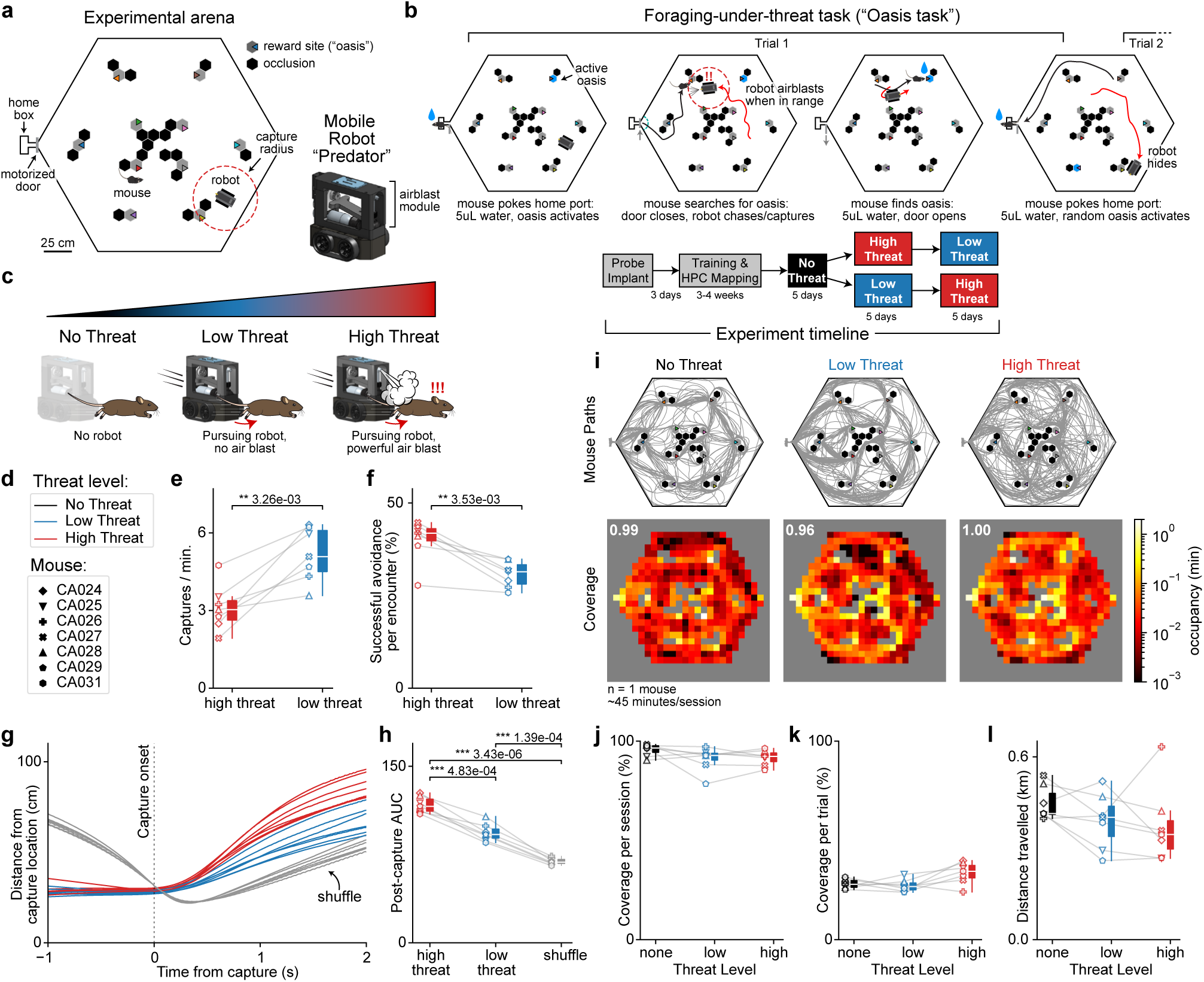
A foraging-under-threat task that combines broad spatial coverage with experimentally controlled levels of predatory threat. **a.** Schematic view of the interaction arena. Key components include a home box gated by a motorized door, occlusions with wireless reward ports (grey “oases”; reward port location marked with colored triangles), unrewarded occlusions (black), and an air blasting mobile robot “predator”. The red dashed circle indicates the omnidirectional capture distance (∼32 cm) of the robot. **b.** Top: “Oasis” task design. The mouse started a trial by nose-poking the home box port, which randomly activated 1 out of the 10 oasis sites. Upon entering the arena (entry threshold indicated by the green radius) the home box door closed and the robot started to pursue the mouse, air blasting it when within capture distance. Meanwhile, the mouse searched oases until it found the activated site. It then received a water reward and the home box door opens. The mouse returned to the home box and triggered the next trial. Bottom: experimental timeline (see Methods). **c.** Predator threat levels. No threat: robot is not present; Low threat: the robot is present and pursues the mouse, but the air blast is disabled. High threat: the robot is present, pursues the mouse, and the air blast is enabled. **d.** Legend for individual mice (n=7) and threat levels. **e.** Capture rate decreased in high threat compared to low threat (paired t-test (n=7 mice): t(6)=4.72, p=0.003). **f.** Percentage successful avoidance after encountering the robot (see Methods) increased in high threat compared to low threat (t(6)=4.64, p=0.004). **g.** Mouse escape responses, quantified as the distance from the location of the capture triggered on the time of the capture. Each line is the average of all captures from one mouse, red lines are high threat averages, blue lines are low threat averages. Grey lines are captures generated by circularly shuffling the mouse’s position relative to the robot’s (Methods). The dotted vertical line indicates the time of capture (t=0). **h.** Area under the distance curve (AUC, m⋅s) following capture decreased from high threat to low threat (t(6)=8.34, p=4.8e-4). Post-capture AUC in both threat levels was significantly elevated relative to the shuffle averages (shuffle vs. high threat: t(6)=19.6, p=3.4e-6; shuffle vs. low threat: t(6)=10.4, p=1.4e-4). **i.** Top: Example paths of a single mouse from a representative session from each threat level (n=3 sessions). Bottom: corresponding occupancy for each session, computed using 10 cm x 10 cm spatial bins. Heat map indicates bin occupancy in minutes, grey regions indicate areas that were impossible to visit (outside of the arena, within obstacles). Top left number, the fraction of bins visited. **j-l.** Coverage per session (∼45 minutes) (**j**; %; high vs low: t(6)=0.42, p=1.00; high vs none: t(6)=-1.84, p=0.35; low vs none: t(6)=-1.66, p=0.45), coverage per trial (**k**; %; high vs low: t(6)=2.74, p=0.10; high vs none: t(6)=2.39, p=0.16; low vs none: t(6)=-0.52, p=1.00), and distance travelled per session (**l**; km; high vs low: t(6)=-0.343, p=1.00; high vs none: t(6)=-1.37, p=0.66; low vs none: t(6)=-1.82, p=0.36) across threat level; no significant differences found. Boxplots in all figures depict the median (white horizontal line), 25^th^ and 75^th^ percentiles (solid box), and ±IQR x 1.5 (upper and lower vertical lines). All plots are annotated with Bonferroni-corrected p-values less than 0.05: *= p<0.05, **=p<0.01, ***=p<0.001.

Importantly, we manipulated the threat level of the robot across three experimental conditions: 1) a no-threat condition (foraging task only, no robot present; mice never experienced the robot), 2) a low-threat condition (the robot pursued the mouse, but the air-blast was inactive) and, 3) a high-threat condition (the robot pursued the mouse with an active air-blast; Figure 1c). After training the mice in the Oasis task, we found that they were sensitive to the threat level of the robot. Specifically, mice were captured less frequently when the air-blast was active (captures/min.: high threat=3.1±0.9, low threat=5.2±1.0, p=0.003; Figure 1e) and were better at avoiding the high threat robot’s location, evading capture more frequently even when in close proximity to the robot (Methods; % avoidance success: low threat=31±4, high threat=40±6, p=0.004; Figure 1f). Furthermore, mice displayed a significantly stronger escape response to a capture in the high threat condition versus the low threat condition, demonstrating the aversive nature of the air-blast (escape area under the curve—AUC, m⋅s: low threat=93.7±7.6, high threat=117.0±7.0, p=4.83e-4; Figure 1g,h). Interestingly, the escape response in both conditions was greater than a shuffle control (Methods; AUC of shuffled paths=69.2±2.8 m⋅s vs. low threat, p=1.39e-4; vs. high threat, p=3.43e-6; Figure 1h), indicating that the mice still found the robot in the low threat condition inherently threatening at close range, but less so than the robot in the high threat condition.

After training, we observed that mice typically visited most arena locations across all threat conditions (Figure 1i). We quantified this observation by calculating the average arena coverage for each mouse and found that it did not significantly vary when averaged per session (% coverage/session: no threat=95.6±3.1, low threat=91.0±6.1, high threat=91.6±4.9; Figure 1j) or per trial (% coverage/trial: no threat=28.1±2.3, low threat=27.3±3.1, high threat=33.6±5.4; Figure 1k). Furthermore, mice covered large distances per session regardless of the threat condition (kilometers per session: no threat=0.45±0.06, low threat=0.39±0.09, high threat=0.37±.13; Figure 1l). We also assayed several other behavioral performance metrics, and found that most did not vary by threat level, although we observed a trend in most mice towards less efficient task performance when the threat level was high, as previously observed^46^ (Supplementary Figure 1). In summary, we developed a foraging-under-threat task that combines broad spatial coverage with experimentally controlled levels of predatory threat, enabling the investigation of hippocampal representations in the presence of an actively pursuing, mobile predator of varying threat level.

### Hippocampus is necessary for efficient goal-directed foraging and mobile predator evasion

We next tested the role of the hippocampus in the Oasis task using muscimol inactivation (see Methods). We trained a separate cohort of mice (n=7) in the Oasis task and once they reached stable task performance we reversibly inactivated the dorsal hippocampus by bilaterally injecting saline (control) or muscimol on alternating days (Figure 2a). We assessed behavior in both no threat and high threat conditions (Figure 2b) and qualitatively observed that during sessions with hippocampal inactivation vs saline, mice took longer and less direct routes between oases (Figure 2c). We then quantified this observation, finding that muscimol significantly reduced both the number of rewards per minute (no threat: saline=1.82±0.57, muscimol=0.99±0.40, p=0.0096; high threat: saline=1.18±0.56, muscimol=0.46±0.39, p=3.6e-4; Figure 2d) and navigation efficiency (Methods; no threat: saline=0.78±0.030, muscimol=0.70±0.040, p=0.0028; high threat: saline=0.70±0.054, muscimol=0.58±0.068, p=0.0085; Figure 2e) while significantly increasing spatial coverage per trial (% coverage; no threat: saline=23.3±3.0, muscimol=33.3±5.5, p=0.0066; high threat: saline=30.4±5.4, muscimol=50.2±12.2, p=0.014; Figure 2f) in both threat conditions.

**Figure 2.**
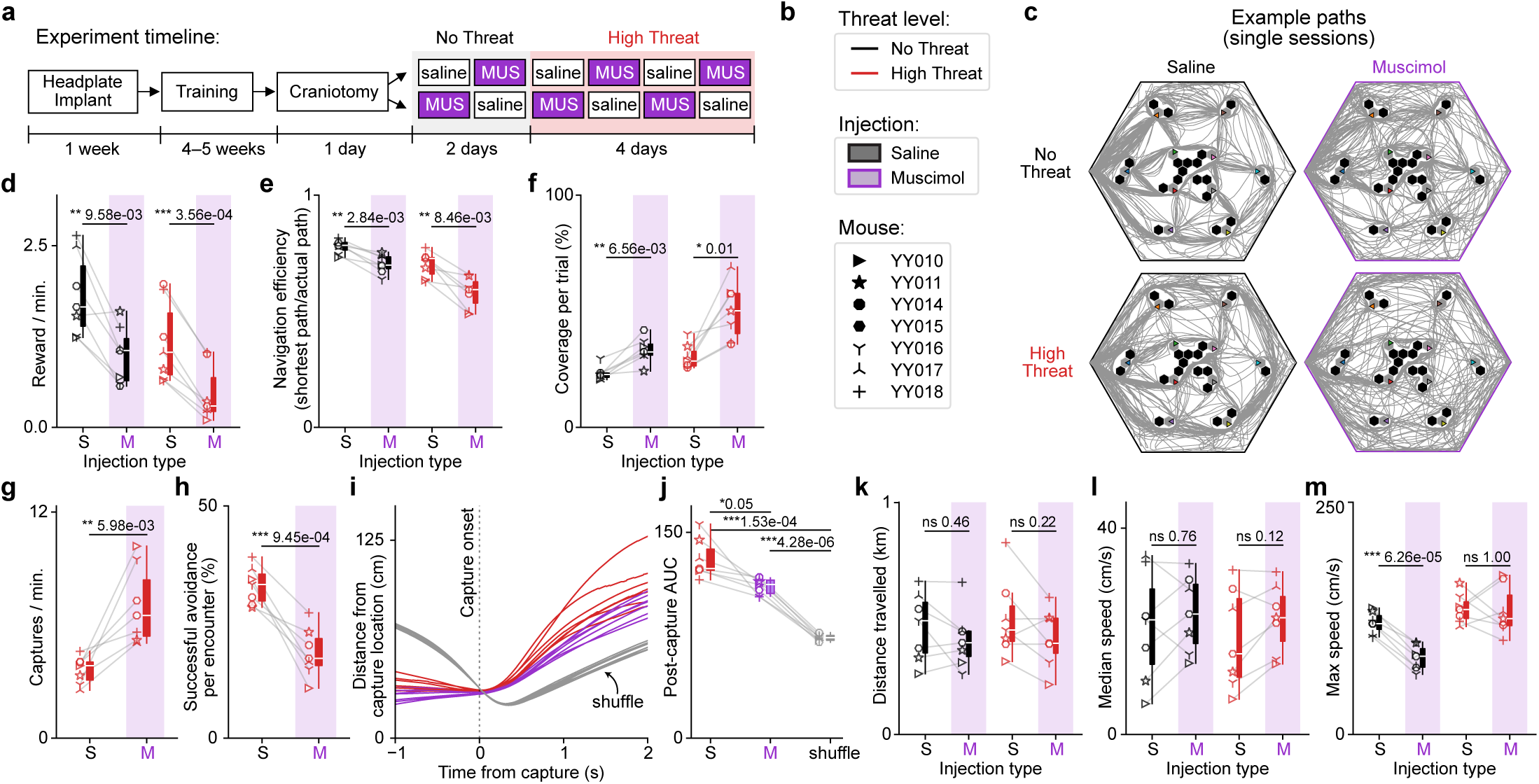
Hippocampus is necessary for efficient goal-directed foraging and mobile predator evasion. **a.** Experimental timeline for muscimol experiments (Methods). **b.** Legend for mice (n=7), threat level, and injection conditions (saline = black, muscimol = purple). **c.** Example paths over single sessions (∼30 minutes) for one mouse (YY014) from the four conditions. **d.** Reward rate decreased during muscimol injection sessions in both no threat (paired t-test (n=7 mice): t(6)=-4.4, p=0.0096) and high threat sessions (t(6)=-8.19, p=3.6e-4). In this plot and the following, no threat mouse averages are black, high threat mouse averages are red, and muscimol averages are marked by purple boxes. **e.** Path efficiency (average shortest path / actual path between reward sites; Methods) decreased during muscimol injection sessions in both no threat (t(6)=-5.6, p=0.0028) and high threat sessions (t(6)=-4.5, p=0.0085). **f.** Percent coverage per trial increased during muscimol injection sessions in both no threat (t(6)=4.7, p=0.0066) and high threat sessions (t(6)=4.0, p=0.014). **g.** Capture rate in the high threat condition increased after muscimol injection (t(6)=4.2, p=0.0060). **h.** Percentage successful avoidance after encountering the robot decreased following muscimol injection (t(6)=-6.0, p=9.5e-4). **i.** Escape response following capture. Formatting as in Figure 1g, except red lines indicate the saline condition, while purple lines indicate the muscimol condition. **j.** Post-capture AUC (m⋅s) per mouse decreased in the muscimol condition (t(6)=-3.3, p=0.050). Capture responses in saline and muscimol sessions were significantly elevated compared to shuffle (shuffle vs saline: t(6)=10, p=1.5e-4; shuffle vs muscimol: t(6)=19, p= 4.3e-6). **k.** Total kilometers travelled per session did not vary with injection type in either no threat (t(6)=-1.3, p=0.46) or high threat sessions (t(6)=-1.9, p=0.22). **l.** Median speed did not vary with injection type in either no threat (t(6)=0.95, p=0.76) or high threat sessions (t(6)=2.3, p=0.12). **m.** Average maximum speed decreased in muscimol sessions in the no threat condition (t(6)=-11, p=6.3e-5), but an average maximum speed difference was not observed across injection conditions in the presence of the high threat predator (t(6)=-0.22, p=1.0).

Hippocampal inactivation also impaired the ability of mice to evade the mobile predator in the high-threat condition. In muscimol compared to saline sessions, mice were captured more frequently (captures/minute: saline=3.6±0.7, muscimol=7.0±2.1, p=0.006; Figure 2g) and were less able to successfully avoid capture when in close proximity to the robot (see Methods; avoidance success %: saline=32.8±4.0, muscimol=18.4±5.4, p=9.45e-4; Figure 2h). Furthermore, we found that in muscimol vs saline sessions, mice moved a shorter cumulative distance immediately after captures (Figure 2i), indicating a moderately impaired escape response (area under the distance curve, AUC, m⋅s: saline=131.0±14.4, muscimol=110.0±5.9, p=0.05; Figure 2j). Nevertheless, post-capture escape distances remained significantly greater than a shuffle control (shuffle AUC, m⋅s: 73.2±2.5 vs. saline, p=1.5e-4; vs. muscimol, p=4.3e-6; Figure 2i,j) in both saline and muscimol sessions, indicating that the air blast remained aversive following hippocampal inactivation. Importantly, these behavioral deficits could not be simply attributed to impaired locomotion, as we did not find a reduction in the distance traveled per session (kilometers; no threat: saline=0.47±0.15, muscimol=0.41±0.13, p=0.46; high threat: saline=0.50±0.17, muscimol=0.42±0.13, p=0.22; Figure 2k) or reduced median running speed (cm/s; no threat: saline=20.9±10.8, muscimol=23.4±7.4, p=0.76; high threat: saline=18.5±9.7, muscimol=22.5±6.7, p=0.12; Figure 2l) in muscimol vs saline sessions. Although maximum speed was significantly reduced by muscimol injection during the no-threat condition (cm/s: saline=120.0±11.7, muscimol=82.6±13.4, p=6.3e-5), there was no significant effect in the high threat condition (cm/s: saline=136.0±16.0, muscimol=133.0±26.6, p=1.0), demonstrating that mice remained capable of running rapidly when faced with the predatory robot (Figure 2m). Together, these results demonstrate that hippocampus is necessary for efficient execution of the Oasis task in terms of both goal-directed foraging and mobile predator evasion.

### Hippocampus maintains a spatial code of self-location that is largely unaffected by a mobile predatory threat

We next investigated the hippocampal spatial code using the broad spatial coverage and different threat conditions afforded by the Oasis task. We chronically implanted Neuropixels 2.0 probes targeting dorsal CA1 of the hippocampus in n=7 mice as they performed the Oasis task. Using Kilosort^48^, we identified 36,368 single units across 111 sessions (328±53 units/session) including all three threat conditions. We simultaneously recorded from dozens of place cells across all conditions (Methods; Figure 3a), finding that the place fields typically fully tiled the environments (Figure 3b). Out of the 36,368 units, 9,050 (24.9%) were classified as place cells (Methods; Figure 3c). Notably, the number of units per session, the number of place cells per session and the fraction of place cells per session deviated very little from session to session (standard deviation within each mouse: 28.4±16.7 units per session, 14.4±6.5 place cells per session, 3.4±1.2% place cell fraction; Figure 3d) which allowed us to stably record from 81±20 place cells per session over the task duration (the task conditions presented here spanned periods of 18-28 days; Supplementary Figure 2).

**Figure 3.**
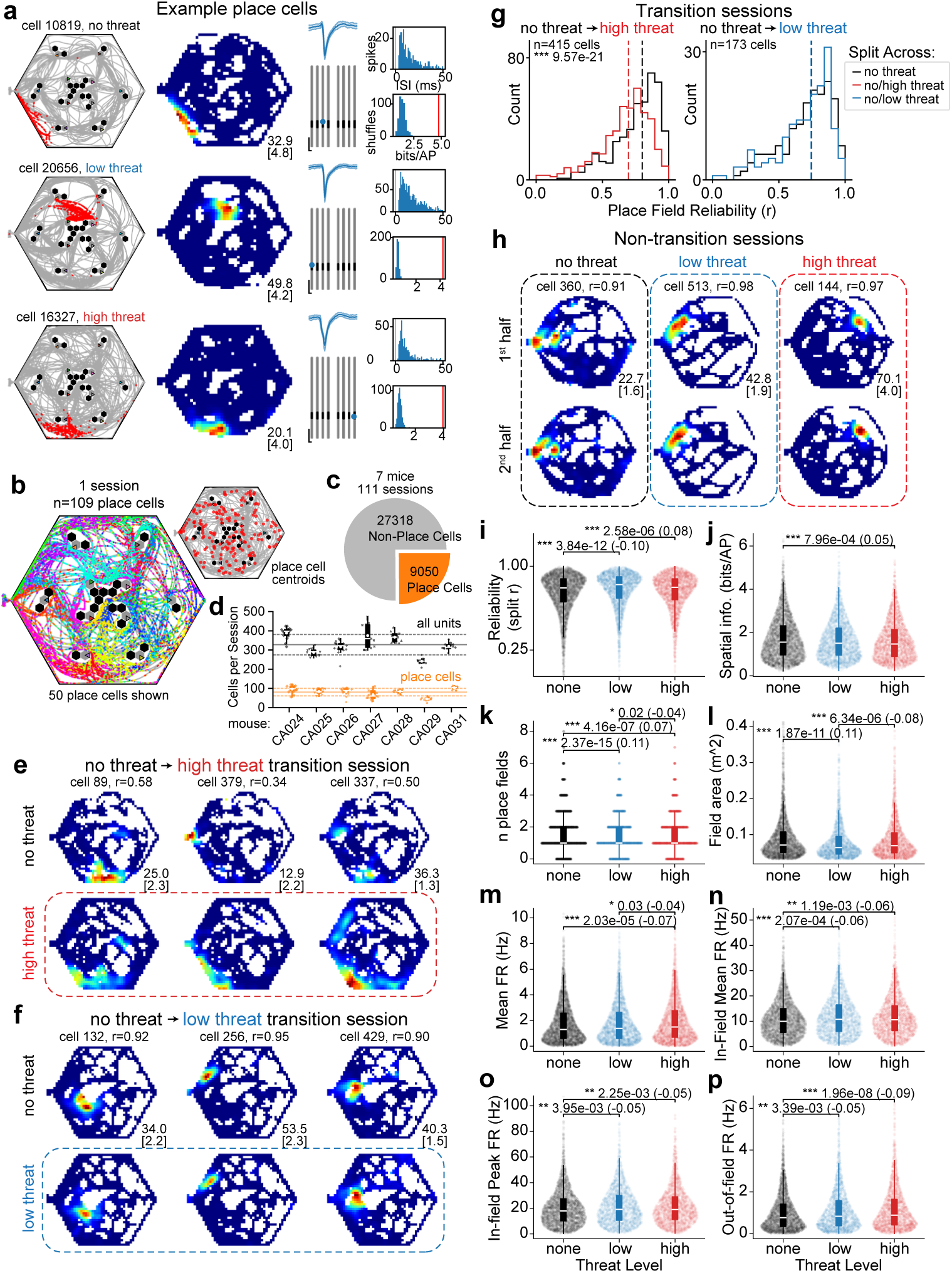
Hippocampus maintains a spatial code of self-location that is largely unaffected by a mobile predatory threat. **a.** Representative place cells from sessions sampling each threat condition. Left: mouse paths within the arena (grey lines) overlaid with the location of the mouse when each cell spiked (red dots). Middle: spike rate map with the peak spike rate and [spatial information] indicated in the lower right. Right: spike waveform (mean±STD), unit location on the Neuropixels 2.0 shanks (blue dot; grey indicates all available channels; black indicates simultaneously recorded channels), inter-spike interval histogram, and spatial information shuffle test results (blue histogram is the shuffled information, red vertical line is the information in the observed rate map; Methods). **b.** Spatial spiking patterns of 50 place cells (out of 109 recorded) from a representative session (different color for spikes from each place cell). Inset: red dots indicate place field centroids from all 109 place cells simultaneously recorded. **c.** Proportion of non-place and place cells across all sessions from all mice. **d.** Black: number of simultaneously recorded units per session (individual dots) for each mouse, along with the mean±STD indicated by horizontal solid and dashed lines across mice. Orange: same formatting for simultaneously recorded place cells per session, per mouse. **e.** Example place cells with varying degrees of remapping after introduction of the high threat robot predator. Rate map formatting as in **a**. Place cell reliability (r) across threat conditions is annotated at the top of the plot. High threat rate maps are outlined in red dashed lines. **f.** Example place cells with little remapping after introduction of the low threat predator. Formatting as in **e**, except low threat maps are outlined in blue dashed lines. **g.** Left: place field reliability in no threat to high threat switch sessions. Black histogram: the place field reliability computed within the no threat portion of the session. Red histogram: place field reliability computed between the no threat and high threat portions of the session. Place field reliability significantly decreased across the no threat to high threat portions (Wilcoxon signed-rank: W=20040, p=9.6e-21). Right: place field reliability in the no threat to low threat switch sessions. Place field reliability did not significantly change across the no threat and low threat portions (W=6823, p=0.86). **h.** Example place field reliability within sessions (first half to second half spatial correlations) at constant threat level. Dashed lines indicate the threat level of each place cell’s session. Formatting as in **e-f**. **i-p.** Place field properties for place cells across threat levels. For all plots, each dot indicates a place cell, and the color indicates the threat level. Overall, place cell properties were highly similar across threat level with small effect sizes (statistical results in Supplementary Table 1). Statistical tests used were Kruskall-Wallace (KW) tests and Mann-Whitney U (MWU) tests for post-hoc comparisons. For post-hoc tests, all reported p-values are Bonferroni corrected for multiple comparisons. Effect size (noted in parentheses next to p-value) for KW tests is reported as the eta-squared value, while for MWU tests it is rank-biserial correlation.

Previous studies found that the introduction of a fearful stimulus or stationary robot predator induced remapping of hippocampal place cells. To test whether the first encounter with the robot induced remapping, we designed “transition sessions” where the mouse initially foraged in the no-threat condition (without the robot) for the first half of the session, and then either the high threat (blast-enabled) or low threat (blast-disabled) robot was introduced for the first time in the last half of the session (n=4 no threat to high threat sessions, n=2 no threat to low threat sessions). We identified place cells in the no threat half of each session and examined how their place fields changed in the low or high threat half of each session. We found that many no threat place cells changed their firing patterns (remapped) after the sudden switch to the high threat condition (Figure 3e), while not many place cells remapped after the sudden switch to the low-threat condition (Figure 3f). To quantify these observations, we compared the place field correlations (reliability) within the two halves of the no threat condition only to the place field correlations between the no threat and either high or low threat conditions. We found significantly lower place field correlations across the no threat to high threat transition compared to the no threat only condition (n=415 place cells; median[IQR] of place cell correlation: no threat-high threat=0.70[0.56-0.80], within no threat=0.80[0.67-0.89], p=9.57e-21; Figure 3g left), but no significant difference in correlations across the no threat to low threat transition compared to the no threat only condition (n=173 place cells; place cell correlation: no threat-low threat=0.74[0.59-0.85], within no threat=0.75[0.60-0.86], p=0.86, Figure 3g right). Thus, place cells remapped only after the first encounter with a high threat predator.

We next asked whether the spatial coding properties of place cells were affected by the presence of the mobile threat. We considered only non-transition sessions which occurred either before the mouse ever experienced the robot, or at least 1 day after mice encountered the robot for the first time (n place cells/n sessions: no threat=3949/45, low threat=2496/32, high threat=2605/34). We quantified place cell spatial reliability (split session correlation; Figure 3h), spatial information, number of fields per place cell, place field area, mean firing rate, in-field mean firing rate, in-field peak firing rate and out-of-field firing rate (Figure 3i-p) and found that these properties were largely unaffected by robot presence and threat level (Supplementary Table 1; Supplementary Figure and Table 2) and highly similar to previous research from open field foraging in large environments^49–56^. We did note several exceptions where significant differences across threat condition were found, but these were associated with very small effect sizes (increase in reliability between no and low threat conditions, p=3.84e-12, rank-biserial correlation (r_g_)=-0.10, Figure 3i; decrease in place field number between no and low threat, p=2.37e-15, r_g_=0.11, Figure 3k; and a decrease in field area between no and low threat, p=1.87e-11, r_g_=0.11, Figure 3l; see all statistics in Supplementary Table 1). Overall, the large majority of place field properties were not significantly impacted by robot threat level (even when quantified per mouse, Supplementary Figure and Table 2) and the few significant effects across cells had small effect sizes (all r_g_ <= 0.11; Supplementary Table 1). Therefore, we conclude that the hippocampus maintains a spatial code of self-location that is largely unaffected by a mobile predatory threat.

### Non-local representations occur in the presence of a mobile threat and the non-local representations during immobility in particular were modulated by predator interactions

Next, we asked whether population decoding of self-location was affected by the presence of the robot predator. We used the spiking of all simultaneously recorded units per session (331.99±56.61 units/session) and Bayesian decoding to determine the most likely position of the mouse at each time point (Figure 4a). We observed that when the mouse was moving (speed >5 cm/s) the distance between the mouse’s location and the decoded location (decoding error) was relatively low, but when the mouse was stationary (speed < 5 cm/s) the decoded location frequently represented remote positions far from the mouse’s current location (Figure 4b-d). Across all mice and threat conditions, the mean decoding error significantly increased from 20.8±4.4 cm when the mouse was moving to 48.8±15.4 cm when the mouse was stationary (p=4.58e-6; Figure 4e). This analysis establishes the existence of non-local hippocampal representations in the presence of a mobile threat.

**Figure 4.**
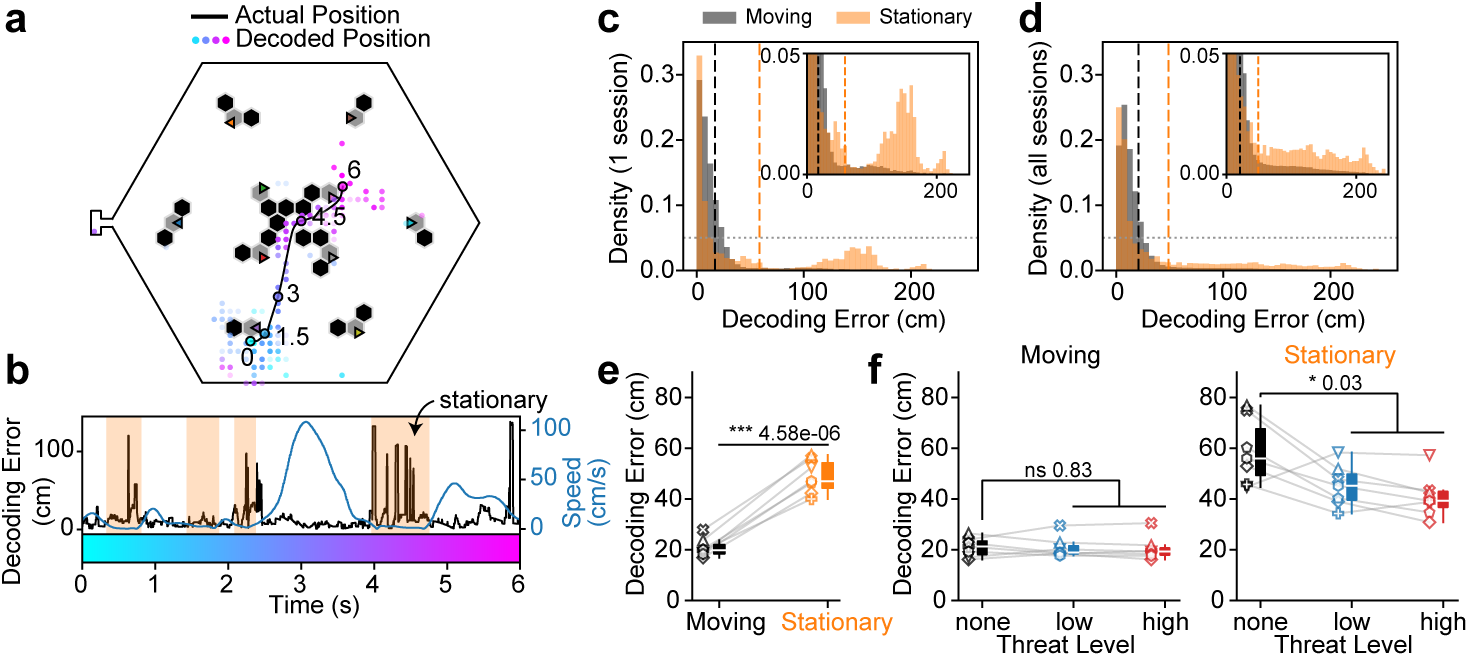
Non-local representations occur in the presence of a mobile threat and the non-local representations during immobility in particular were modulated by predator interactions. **a-b.** Example decoder performance for a 6s portion of a single trial. **a.** The black line indicates the mouse position over time, annotated with a colored dot every 1.5 seconds. The decoded position over time is plotted as colored dots, where the color indicates the elapsed time (see color scale in **b**). Note that the color gradually transitions from the start to the end of the trajectory, indicating that the decoder tracked the mouse’s true location over time. **b.** Decoding error (black) and mouse speed (blue) over time (color scale) in the 6s period from **a**. Stationary periods (speed <5cm/s) are denoted by orange boxes, and characterized by jumps in decoding error (ie. non-local events). **c.** Distribution of decoding errors for a single session when the mouse was moving (black) or stationary (orange). Dashed lines indicate the mean. Inset: zoomed view of the error density between 0 and 0.05 (indicated by dashed horizontal line). **d.** Distribution of decoding error across all sessions. Formatting as in **c**. **e.** Decoding error significantly increased when the mice were stationary (mean across all sessions for each mouse; lines connect each mouse; paired t-test (n=7 mice): t(6)=-15.5, p=4.58e-06). **f.** Left: Decoding error when mice were moving did not change as a function of threat level (mean across all sessions for each threat level for each mouse; lines connect each mouse; t(6)=0.23, p=0.83). Right: Decoding error when mice were stationary significantly decreased between no threat and low/high threat (mean across all sessions for each threat level for each mouse; lines connect each mouse; t(6)=2.81, p=0.031). ns=p>0.05.

We then quantified the decoding error between the no threat condition and the two threat conditions while the mouse was moving, and found no significant differences (no threat=21.0±3.7 cm, threat=20.7±4.4 cm, p=0.83; Figure 4f, left). However, when the mouse was stationary, we observed a significant decrease in the mean decoding error between the no threat and the two threat conditions (no threat: 58.5±12.9 cm, threat: 43.1±7.8 cm, p=0.03; Figure 4f, right). Therefore, we established the existence of non-local representations in the presence of a mobile threat and determined that the non-local representations during immobility in particular were modulated by predator interactions.

### When the mouse is in the arena, hippocampus increasingly represents remote locations as threat level increases and mouse-to-robot-distance decreases

We next asked when and how these non-local representations were modulated by the presence of the threat. Inspired by previous approaches^34,57,58^, we isolated decoding events during immobility that were remote from the mouse’s location, continuous, and had high decoding quality (Methods; Figure 5a). This approach identified 32,007 non-local events from 100 sessions (see example events in Figure 5b).

**Figure 5.**
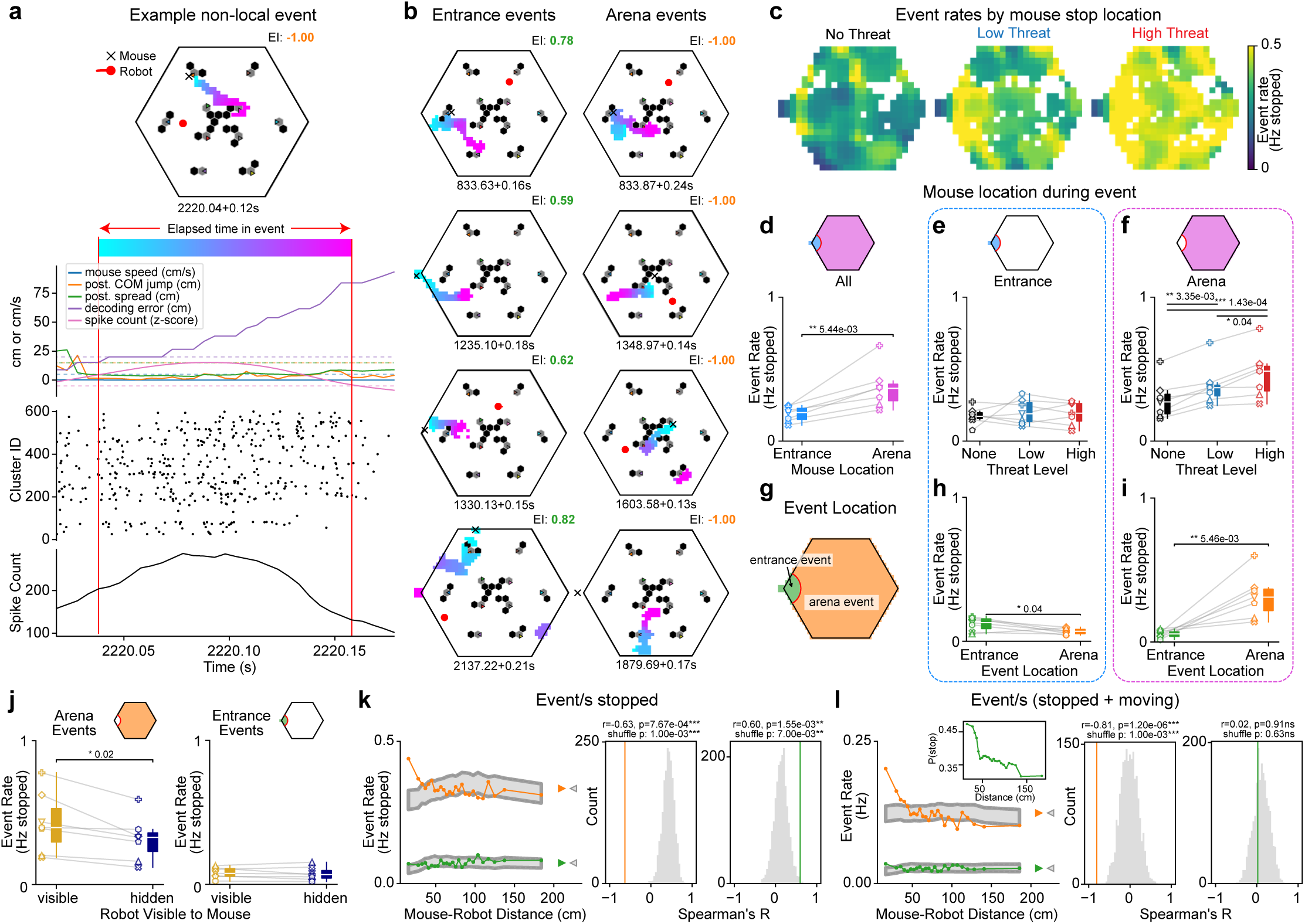
When the mouse is in the arena, hippocampus increasingly represents remote locations as threat level increases and mouse-to-robot-distance decreases. **a.** An example non-local event. Top: The mouse location at the start of the event is indicated by a black x. The robot location throughout the event is indicated by a red line, terminated with a red dot at the end of the event. The decoded position throughout the event is colored according to the time elapsed in the event. Entrance Index (EI; Methods) and event duration are annotated in the top right; the event start time is annotated underneath. Middle: decoding analysis metrics over time (solid lines) and their thresholds (dashed lines of matched color) for non-local event detection (Methods). Spike count (z-score) is arbitrarily scaled to the y-axis. Bottom: spike times for the spike clusters included in the decoder, along with the binned and smoothed spike count across clusters. Red vertical lines indicate the non-local event boundaries. **b.** Example events that visited the entrance (left column) or arena (right column). Formatting as in **a**. **c.** Non-local event rate when mouse was stopped as a function of mouse (stopped) location, separated by each threat condition (mean across all mice and sessions for each threat level). **d.** Non-local event rate per time stopped significantly increased when the mouse was in the arena (pink) compared to the entrance (blue; mean across all sessions for each mouse location for each mouse; lines connect each mouse; paired t-test (n=7 mice): t(6)=4.24, p=0.005). **e.** Non-local event rates did not vary by threat level when the mouse was in the entrance (mean across all sessions for each threat level for each mouse; lines connect each mouse; high vs low: t(6)=-0.65, p=1.00; high vs none: t(6)=0.43, p=1.00; low vs none: t(6)=0.71, p=1.00). **f.** Non-local event rates significantly increased with increasing threat level when the mouse was in the arena (mean across all sessions for each threat level for each mouse; lines connect each mouse; high vs low: t(6)=3.44, p=0.041; high vs none: t(6)=10.3, p=1.4e-4; low vs none: t(6)=5.83, p=0.003). **g.** Non-local events were classified into entrance events (green, EI>0) or arena events (orange, EI<0; Methods) based on locations encoded during each event (EI, Entrance Index). **h.** When the mouse was in the entrance, there was a small increase in the rate of non-local events visiting the entrance (mean across all sessions for each mouse; lines connect each mouse; t(6)=-2.62, p=0.040). **i.** When the mouse was in the arena, there was a large, significant increase in the rate of non-local events visiting the arena (mean across all sessions for each mouse; lines connect each mouse; t(6)=4.24, p=0.005). **j.** Left: The rate of arena non-local events significantly increased when the robot was visible compared to when it was hidden (mean across all robot sessions for each visibility for each mouse; lines connect each mouse; t(6)=-3.19, p=0.019). Right: a difference in the rate of entrance non-local events based on robot visibility was not observed (mean across all robot sessions for each visibility for each mouse; lines connect each mouse; t(6)=-0.64, p=0.55). **k.** Left: Stopped rate for arena non-local events (orange line) and entrance non-local events (green line) vs mouse-robot distance (all robot sessions from all mice included). 95^th^ percentiles of circularly shuffled non-local events (with respect to mouse, robot locations) is indicated in grey for each event type, and the corresponding mean of the shuffle and real events are validated by matching arrows on the right. Middle, right: Correlation between non-local event rate and mouse-robot distance. Arena non-local events significantly increased as the mouse-robot distance decreased (middle; true r=-0.63; shuffle 95% CI [0.12, 0.67], n=2000 shuffles). Entrance events significantly decreased as the mouse-robot distance decreased (right; true r=0.60; shuffle 95% CI [-0.17, 0.47]). **l.** Non-local event rate for arena non-local events (orange line) and entrance non-local events (green line) vs mouse-robot distance across all behavioral times (stopped and moving; all robot sessions from all mice included). Inset: The probability of the mouse being stopped increased as mouse-robot distance decreased, otherwise, formatting is as in **k**. Large significant increase in arena non-local event rate as mouse-robot distance decreased (middle; true r=-0.81; shuffle 95% CI [-0.42, 0.41]), and no significant change observed for entrance non-local event rate with mouse-robot distance (right; true r=0.023; shuffle 95% CI [-0.29, 0.48]).

Based on our previous observations that avoidance behaviors and the stationary decoding error varied with threat level (Figure 1d-h; Figure 4f), we examined the stationary (stopped) event rate as a function of the mouse’s location across each threat level (Figure 5c). Qualitatively, we noticed that stopped event rates were higher in the arena than near the entrance and the event rate in the arena scaled with threat level (Figure 5c). To quantify this effect, we separated events when the mouse was in the entrance (home box + within 15cm of the door) or in the arena, calculated the event rate (events per second stopped) and confirmed our observation that the event rate increased significantly when the mouse was in the arena (mouse in entrance=0.12±0.051 Hz, mouse in arena=0.37±0.15 Hz, p=0.005; Figure 5d). Next, we quantified event rates across each threat level and found that there was no relationship between event rate and threat level when the mouse was stopped in the entrance (no threat=0.18±0.060 Hz, low threat=0.21±0.090 Hz, high threat=0.19±0.080 Hz; no vs low threat, p=1.00; no vs high threat, p=1.00; low vs high threat, p=1.00; Figure 5e), but found significant increases in event rate as threat level increased when the mouse was stopped in the arena (no threat=0.29±0.14 Hz, low threat=0.39±0.14 Hz, high threat=0.47±0.17 Hz; no vs low threat, p=0.003; no vs high threat, p=1.43e-4; low vs high threat, p=0.04; Figure 5f). These results demonstrate that the frequency of hippocampal non-local events increased when predatory threat was high, and that this effect is specific to behavioral epochs when the mouse was in the arena (i.e. when the robotic threat is most dangerous).

We next asked whether particular remote locations were differently represented when the mouse was in the entrance or the arena by classifying each event as either an entrance event or arena event (Methods; Figure 5g; see example entrance and arena events in Figure 5b). We found that when the mouse was stopped in the entrance the non-local events represented the entrance only a small amount more often than the arena (entrance events=0.12±0.047 Hz, arena events=0.069±0.021 Hz, p=0.04; Figure 5h). In contrast, when the mouse was stopped in the arena non-local events represented the arena far more often than the entrance (entrance events=0.055±0.025 Hz, arena events=0.32±0.15 Hz, p=0.005; Figure 5i). This finding establishes that when the mouse is in the arena, non-local events represent other locations in the arena more than the entrance, possibly to aid avoidance or escape from the robotic threat.

We next asked whether non-local representations when the mouse was stopped in the arena depended on interactions with the robot predator. First, we asked if the rate of arena events and entrance events depended on whether the robot was visible or hidden from the mouse. We found a significant increase in the rate of arena events when the robot was visible (visible=0.43±0.21 Hz, hidden=0.32±0.16 Hz, p=0.02; Figure 5j, left), but did not see any dependence of the rate of entrance events on robot visibility (visible=0.080±0.037 Hz, hidden=0.074±0.047 Hz, p=0.55; Figure 5j, right). Second, we asked whether stopped event rate depended on the proximity of the robotic threat by binning the distance between the mouse and the robot, calculating the event rate in each bin and then assessing significance by comparing to event rates computed from a set of matching, but circularly permuted event times (Methods). We found that the rate of arena events significantly increased as the mouse-robot distance decreased (Spearman r=-0.63, p=7.67e-4; shuffled p=1.00e-3; Figure 5k, orange; Supplementary Figure 3a), but in contrast, the rate of entrance events actually somewhat decreased as the mouse-robot distance decreased (Spearman r=0.60, p=1.55e-3; shuffled p=7.0e-3; Figure 5k, green; Supplementary Figure 3b). Therefore, when the mouse was in the arena, it more frequently represented remote locations in the arena when the robotic threat was in close proximity.

Thus far, we focused on event rate as a function of time stopped, largely because non-local representations predominantly occur when the mouse is stationary (see Figure 4). Interestingly, we found that most mice stopped more as the mouse-robot distance decreased (Figure 5l, inset; Supplementary Figure 3e), which should lead to an increase in non-local events. To test this, we repeated the above mouse-robot distance analysis, but normalized the event rates by the total time the mouse was tracked (including both stopped or moving times) and found a similar, though even stronger, increase in arena event rate as the mouse-robot distance decreased (Spearman r=-0.81, p=1.20e-6; shuffled p=1.00e-3; Figure 5l, orange; Supplementary Figure 3c). Similarly, the rate of entrance events did not increase as the mouse-robot distance decreased (Spearman r=0.02, p=0.91; shuffled p=0.63; Figure 5l, green; Supplementary Figure 3d). These findings demonstrate that the effect of robot proximity is two-fold: first, when the robot is close, mice are more likely to stop, which increases the likelihood of non-local events, and, second, when the robot is close, the number of events occurring per time stopped also increases, reflecting more frequent representations of remote locations.

Although we found that the spatial code of self-location was largely unaffected by the mobile threat (Figure 3), an alternative explanation for our mouse-robot distance dependent decoding result could be that the spatial properties of individual place cells change when the robot is near versus far or when the robot is visible or not. However, when we analyzed place field reliability based on robot distance or visibility, we found that these factors only had weak effects on place field correlations (Cohen’s D<0.15; Supplementary Figure 4a,b). We also examined whether properties of the decoding analysis could explain the change in non-local event detection rates at different mouse-robot distances, but found no systematic relationship between non-local event properties and mouse-robot distance (Supplementary Figure 5). Finally, we tested whether these results were replicable with different criteria for non-local event detection and found that our findings were highly robust across a range of detection criteria (Supplementary Figure 8). Together, these controls demonstrate that the increase in non-local event rates when the robot was threatening, visible and close could not be explained by changes in spatial code properties, changes in the decoding analysis, or changes in the parameters used to identify non-local events. Therefore, we conclude that, when the mouse is in the arena, the hippocampus increasingly represents remote locations as threat level increases and mouse-to-robot-distance decreases.

## DISCUSSION

Here, we developed a novel foraging-under-threat paradigm that enabled us to investigate hippocampal function and spatial coding as mice interacted with a mobile robotic predator. Surprisingly, we found that the spatial code was highly similar with or without the predator. Non-local hippocampal representations, on the other hand, were strongly modulated by predator interactions, becoming more prevalent when the predator was closer and more threatening. Together, these findings demonstrate that the hippocampus maintains a stable cognitive map of the environment that can be used to represent remote locations more when danger is imminent.

Our discovery that moment-to-moment changes in predatory threat modulate the frequency of non-local hippocampal representations raises a key question: what is the function of these non-local representations, and how does this function relate to interactions with a mobile predator? While the function of non-local representations in hippocampus has been widely debated and is an active area of research^59,60^, three main functions are often associated with such representations: supporting memory consolidation^61–63^, recall of past experience (to guide current behavior)^22,23^ or imagination of future paths^17,27,28,30^. Indeed, previous computational simulations predict a selective benefit for planning in predator-prey scenarios^47^ and cluttered environments^47,64^ highly similar to our experiments here, which is most consistent with the recall and planning functions of non-local events and provides a starting point for thinking about their role in behavior.

Consistent with these predictions, based on our observation of an increase in non-local events at short mouse-predator distances while the mouse is in the arena, consolidation appears to be a relatively poor fit for the functional role of these events in our task. Consolidation events typically occur offline, on the order of ∼10 seconds to days after an event, and occur during awake pauses^13,63,65,66^ or sleep^67^. In our predator-prey scenario, it seems unlikely that the animal would choose to pause in close proximity to a predator only to consolidate a memory. If consolidation typically occurs tens of seconds or more after events, then the animal could simply wait until they are out of immediate danger to consolidate—e.g. waiting 10 seconds could be the difference between surviving or being eaten (or in our case, being air-blasted). Therefore, a role for non-local events in planning and/or memory recall is most consistent with our findings and task: the increase in event rate we observed when the robot was close likely represents an increase in online deliberation involving either recall of past escape routes or explicit mental simulation of planned, future escape routes.

Interestingly, both of these functions of non-local events require an accurate and stable cognitive map of the environment. While we found an initial period of remapping when mice first faced a high threat predator, the features of the hippocampal spatial code were largely stable across all threat levels (Figure 3). It is commonly observed that hippocampal place cells remap when exposed to threats^37,40,42,44^ but most previous research did not assess whether overall properties of the spatial code were affected, with one exception that found fear conditioning increased the spatial information of place fields^40^. Thus the combination of our finding that the place code is largely unaffected by predatory threat and that of the prior research indicating an increase in spatial information, suggests that such stability is likely adaptive: when faced with threat, maintaining an accurate cognitive map can be used to facilitate escape, whether through the recall of past experiences or imagination of future paths.

If non-local hippocampal representations aid in predator evasion, the content of non-local events should be important to evaluate potential escape strategies. Several of our results support this idea. First, we found that non-local events largely represent locations that are closer to the mouse when the predator is present. For example, we found that when the robot was present, the decoding error during immobility decreased (Figure 4f) and that when the mouse was in the arena, the non-local events were more likely to represent arena locations than entrance locations (Figure 5i). This is consistent with an increase in the representation of escape trajectories: when the robot is close, hippocampus does not represent locations on the other side of the arena, but instead represents locations that are nearby, potentially charting relevant escape routes from the current location.

Second, we found that the location of the mouse had a large impact on non-local event rates: events were much more frequent when the mouse was in the arena than in the entrance (Figure 5d) and events that occurred when the mouse was in the entrance did not scale with threat-level, while events that occurred while the mouse was in the arena did (Figure 5e-f). This occurred despite the fact that mice spent much more time stopped in the entrance than in the arena (Supplementary Figure 6a-b), suggesting that the change in non-local event rate stems from differences in the behavioral relevance of these two areas. Indeed, when the mouse is in the entrance they occupy a safe shelter that the robot cannot access, while in the arena, exposed to predatory threat, there is a greater need to recall or imagine escape routes.

Finally, we found that the rate of non-local events depended on several variables tied to predator interactions, such as threat level, visibility, and distance (Figure 5e,f,j-l). These findings emphasize that there are specific behavioral epochs within the task where non-local representations may be most useful, namely, when the predator is highly threatening, visible, and nearby. This is further supported by the content of non-local events in these scenarios: only events containing locations in the arena (rather than the entrance) were affected by interaction variables such as visibility and distance (Figure 5j-l; Supplementary Figure 3a-d), suggesting that the mice represent (nearby) behaviorally relevant locations^68^ when danger is most imminent (i.e. in the arena when the robot is closing in). Furthermore, these observations suggest that there is a representation of the distance, position and threat level of the robot predator as it approaches the mouse. While previous work has identified spatial codes for approaching objects^69,70^ and conspecifics^71^, these objects have neutral or potentially positive social valence. Our mobile threat paradigm provides a unique avenue to study how an approaching aversive predator is represented.

Interestingly, we found that mice stopped more frequently when the robot was nearby (Figure 5l, Supplementary Figure 3e, Supplementary Figure 6e), despite this being the moment when the mouse is most in danger. While this may seem counterintuitive, it is important to note that these “pauses” were qualitatively different than long duration freezing responses that often occur when rodents are first exposed to a threat^72–76^. Instead, most of the pauses in the robot’s presence were momentary (median stop duration <1 s in all threat levels; Supplementary Figure 6c-d,f). It is currently unclear whether mice need a pause in locomotion in order to recall or imagine escape routes, or whether mice pause for other purposes and then take advantage of those moments for recall or imagination. We observed that the pauses associated with non-local events when the mouse was in close proximity to the robot were often associated with reorienting movements (e.g. short pausing to change direction) and sometimes occurred during pauses associated with the mouse peeking around an obstacle^46^. While neither of these observations helps to dissociate whether pauses are needed for escape-related non-local events or whether they are useful to attend to the moving robot^77^, they do highlight the role of non-local events for deliberation as mice often re-route after such events. Non-local representations have also been observed during locomotion^27,28,30,78^, which we also observed here with low probability (Figure 4), and so it is further unclear why such mobile non-local events would not predominate over pause-related events for the purpose of escape planning when the threat is close. A possible explanation could be that moving makes this calculation more difficult^79,80^. Further work will be needed to understand the causes and implications of these findings but, either way, the net effect in our case was a dramatic increase in non-local representations during pauses as the mouse-robot distance decreased.

Future research will be needed to explore whether non-local representations are more consistent with recall of past escape routes, explicit mental simulation of planned, future escape routes, or both. We observed that inactivation of hippocampus hindered both the mouse’s ability to find rewards and to avoid the predator (Figure 2). However, specific manipulation and analysis of LFP signatures in hippocampus may help to better understand the mechanisms underlying predator avoidance, particularly if different LFP signatures are associated with the different possible functions of non-local events. Sharp wave ripples (SWRs)^17,22,24^ and theta sweeps^27,28,30,78^ are both functional candidates underlying goal-directed behavior, and therefore could also be involved in mobile threat avoidance. Future experiments leveraging our real-time system to manipulate specific LFP events^22^ (for instance, when the predator is nearby) could reveal the exact situations where this activity is required for predator avoidance. Finally, future analysis will focus on determining whether the non-local events observed here are more predictive of upcoming versus past behavior^17,27^ or, for example, whether non-local event trajectories play out paths that have never been taken by a mouse, which would suggest imagination over recall. However, even without such analysis, our findings indicate that the hippocampus responds to imminent threat by flexibly increasing access to non-local spatial representations that may support adaptive escape behavior.

## METHODS

### Subjects

18 C57BL6/J mice (6 females, 10 males; 8-12 weeks of age at time of implantation) were included in these experiments (of these original mice, 2 were excluded from analysis, leaving a final n=16 mice; 6 females and 8 males; see Data Exclusions section below). Mice were kept on a reversed 12 h:12 h light:dark cycle in humidity- and temperature-controlled rooms (∼60% humidity, 20-22 degrees C). All behavioral subjects were put on a restricted water schedule of 0.8-1.0 mL per day once their body weight stabilized post-surgery^81^. Mice were monitored and their ration was adjusted to maintain 75-80% of their baseline weight. All experimental procedures were approved by the Northwestern University Institutional Animal Care and Use Committee.

### Surgery and electrode implantation

8 mice were implanted with 1 or 2 Neuropixels 2.0 probes^82^ targeting dorsal CA1 of the hippocampus. Probes were first sharpened to a 20 degree bevel, soldered to a ground wire, attached to 3D printed chronic housings^83,84^ and coated with lipophilic dye prior to implantation (DiI or DiO, 1mg/1mL in ethanol). For surgery, mice were anesthetized with isoflurane (3% for induction, 1%–2% for maintenance in 0.8 L/min O₂), with body temperature maintained at 37 °C and ophthalmic ointment applied to prevent corneal drying. To manage pain, buprenorphine-SR-LAB (1 mg/kg subcutaneous) and lidocaine (4 mg/kg subcutaneous at the scalp) were administered. The skull was then exposed, thoroughly cleaned and scored with a scalpel blade. Unilateral or bilateral craniotomies (approximately 1 mm by 1.5 mm) were performed with a dental drill to expose the brain surface. Neuropixels 2.0 probes were inserted using a motorized microdrive (IVM Single, Scientifica) at 1-2µm/s until reaching the final depth (see hippocampal targeting in the next section). The craniotomy was then sealed with either dental cement (C&B Metabond, Parkell) or a soft silicone elastomer (DOWSIL 3-4680 Silicone Gel, Dow Corning) and the probe housing and a custom headplate were cemented in place with more dental cement. A ground pin was then implanted into a small burr hole in the cerebellum and cemented in place. Mice were allowed to recover for a minimum of 3 days before beginning behavioral experiments.

### Hippocampal probe targeting

5 of the mice were implanted unilaterally in the left hemisphere with a single probe centered at coordinates A/P -2.7mm, and M/L -1.9mm relative to bregma and inserted with the mouse’s head rolled -23 degrees to intersect the stratum pyramidale of CA1 at a tangent. In these mice the shanks of the probes were parallel to the coronal plane and lowered 5500-7000 µm below the brain surface. Two mice were implanted bilaterally with each probe centered at A/P -2.3mm, and M/L -2.2 or +2.2 mm relative to bregma and inserted at +15 degrees (left hemisphere) or -15 degrees (right hemisphere) head roll, to avoid collision of the probe housing. In these mice, the shanks of the probes were parallel to the coronal plane and lowered 3000 µm below the brain surface. The last mouse was implanted bilaterally with each probe centered at A/P -2.7mm and M/L -2.75 or +2.75 mm relative to bregma. These probes were oriented such that the shanks were parallel to the sagittal plane and inserted with the mouse’s head rolled 0 degrees to a final depth 5000 µm below the brain surface.

### Electrophysiological recordings

Signals were amplified and digitized at 30kHz by the probes’ on-board electronics and transmitted to the recording computer via a tether cable. OpenEphys^85^ was used to control data acquisition and configure probe settings. The position of the mouse was captured in real time by our tracking system^46^, and the mouse locations from the tracking system were synchronized to the neural recordings by aligning random sequences of digital pulses sent from an Arduino microcontroller to a pair of infrared LEDs visible to the tracking cameras and to the DAQ of the neural recording computer.

### Spike sorting and single-unit selection

Spikes were extracted from the raw Neuropixels voltage traces and clustered using Kilosort 4^48^. Following sorting, we extracted spike waveforms from bandpass filtered (>300Hz), common average referenced, and whitened LFP traces. Noise clusters were removed automatically using a set of waveform and spike-timing criteria inspired by open source methods^86^ (criteria for candidate “good units”: >100 spikes, spike width between 0.05 and 1.0 ms, peaks <= 2, troughs <=1, trough to peak distance < 0.3 ms, spatial spread on the shank between 5 and 70 µm, whitened amplitude between 1 and 40, SNR > 1, refractory violation rate < 0.1, presence ratio > 0.8, correlation with the average spike waveform > 0.2). All spike clusters that passed these criteria were included in the decoding analysis in Figures 4 and 5. To further select only well isolated single-units and reject fast-spiking interneurons for place cell analysis (Figure 3), we only considered units that, in addition to the waveform criteria specified above, had a mean firing rate between 0.05 and 5 Hz and a waveform SNR greater than 2 (Supplementary Figure 7).

### Hippocampal channel mapping

After mice recovered from surgery, they were allowed to freely move for ∼20 minutes within a small box (∼20 x 40 cm) while their position was monitored by overhead cameras (see Interaction arena). Neural recordings were acquired from a sparse channel map along each shank (∼6 mm span across the depth of each shank) to determine which Neuropixels channels were in the hippocampus. This recording procedure was repeated for each shank of each probe over several days. The recorded LFP traces were filtered in the theta band (6-12 Hz) and ripple band (150-250 Hz), Hilbert transformed, and the amplitude of the transformed signals in each band were plotted as a function of the x, y position of each channel on the probe. Additionally, these recordings were spike sorted, and place cells were identified (see Place cell analysis below) and the number of place cells was plotted as a function of the x, y position of the channel belonging to each place cell. These three activity maps (theta power, ripple power, and place cell count) were qualitatively examined and used to manually select a channel map that maximized the number of channels in hippocampus. This procedure was repeated separately for each mouse.

### Interaction arena

We used a version of our previously published^46^ Cellworld arena, obstacles, and robot that were modified to accommodate the Neuropixels recording tether. Modifications are described below, but the key arena features were unchanged from our previous system. The arena was approximately 2.34 m across with 1 m tall walls. The floor consisted of 331 hexagonal cells each inset with two steel nuts to allow for quick placement of magnetic obstacles. Obstacles were opaque hexagonal prisms ∼18cm tall with an ∼11cm radius, with two neodymium magnets (D74-N52, K&J Magnetics) embedded at their base to attach to the floor. For mouse and robot behavioral tracking, a set of four high-speed cameras (STC-CMB401PCL-NIR, Omron Sentech Co.) above the arena streamed video to our real-time tracking and control software, which identified the mouse and robot locations in real time.

To allow for free movement of tethered mice, the entrance to the arena consisted of a gap in the wall with an open top door system automated by a stepper motor and lead screw. The door gated the mouse’s movement between the arena and a home box equipped with a water reward port, optical nose-poke sensor, and separate tracking camera. The obstacles and doorways were redesigned from our previous iteration to have smooth, curved edges to prevent the neural tether from catching. Slack in the tether was controlled by a counterweight system^87^ consisting of two pulleys and a length of fishing line tied to the tether on one end and a small weight on the other (∼1 g).

### Mobile “predator” robot

The robotic predator used in this study was a slightly modified version of our previous robot^46^, with a modified “carapace” on top designed to prevent the Neuropixels tether from catching on the robot. The motors, electronics, and air-blast module were otherwise identical to our previous publication. The robot’s location and heading was tracked in real time using a triangle of tracking LEDs oriented towards the tracking cameras. The robot’s behavior was controlled wirelessly by setting a destination location within the arena and using PID control to generate motor commands that reduced the error of the vector between the robot and the destination. Destinations were set as follows: The arena vision system detected the mouse, and when the mouse was “in view” of the robot (360°, with no obstacle in the line of sight from the center of the robot to the center of the mouse) the robot pursued the mouse with a latency of 3.2 ms. When the mouse was not in view of the robot, the robot proceeded to the last location where the mouse was seen and began to search randomly until the mouse came back into view. When the mouse was visible and within a 32 cm radius, the robot “captured” the mouse by emitting a single air-blast with a 1 s cool-down if the mouse remained in the capture radius. Additionally, the robot was programmed to continually orient towards the mouse’s location when the mouse was within the capture radius to ensure that the aversive blast was always directed at the mouse, but otherwise the robot did not translate in position when the mouse was in radius.

### “Oases”: wireless reward sites

To deliver water rewards in multiple locations around the arena, we constructed “oasis” obstacles with the same visual appearance as “regular” obstacles, but were capable of wirelessly delivering calibrated water rewards. Each oasis contained a water reservoir (∼60 mL) connected to a water port embedded in one side of the oasis via a solenoid valve. Flanking the water port was an optical sensor to detect when a mouse nose-poked the port, triggering the solenoid valve to deliver a 5 µL drop of water when activated. The optical sensor and solenoid valve were controlled by a Raspberry Pi Zero W microcontroller, which was wirelessly connected to the tracking system and experiment service to receive and transmit commands over Wi-Fi. The onboard electronics were powered by a battery pack. Obstacle arrangements consisted of 10 oasis modules and 19 regular obstacles.

### “Oasis” task and training timeline

Our previously published task (“Botevade”^46^), had several features that made hippocampal place cell recording difficult: 1) the design of the doors and return chute made recording from tethered mice challenging, 2) mice chose only a small number of paths to the single goal location, resulting in relatively low arena coverage, and 3) mice often interacted with the robot only once per trial, or not at all. To facilitate neural recordings of place cells and increase the amount of interaction between the mouse and the robot, we developed the “Oasis” task, in which mice foraged for hidden rewards while being pursued by the aversive predator robot. Before the experiment started, mice were placed in a home box near the entrance of the arena and self-initiated a trial by nose-poking the home box reward port for a 5 µL water reward. After trial initiation, one of the available oasis sites was randomly activated (with no cue indicating it was active) and the robot navigated to a location hidden from the entry door. The mouse was then free to enter the arena, and if it passed a threshold of ∼10 cm from the doorway (Figure 1b, green radius near the entry door), the door closed behind it and the robot started to move following the control logic above. After entering the arena, the mouse searched each oasis site to find the active one. Upon reaching the active oasis and receiving another 5 µL reward, the door opened and the mouse was free to navigate back to the home box. Upon reaching the home box and nose-poking the home reward port, the previous trial was ended and the next trial began.

We trained mice to perform this task in stages. In the first stage mice learned that they could receive water from the oases by being placed in a small box in the arena with a single oasis programmed to deliver a 5 µL reward per nose-poke, but with a 5 s timeout. This stage was passed once mice received at least 0.8 mL of water within a single 30 minute session. In the next stage, mice learned to initiate and complete full trials by navigating between an oasis site placed close to the arena entry door and the home box, receiving a 5 µL reward at both reward ports. In this stage, the automated door was introduced, such that anytime the mouse passed the entrance threshold in the arena the door would close until the mouse poked the oasis port. This stage was passed once the mice completed at least 15 trials within 30 minutes (0.5 trials/minute). Once mice learned the trial structure, more oases were progressively added each day (with only 1 being active each trial), with a new oasis only being added once mice passed the 0.5 trials/minute criteria. This training stage continued until the mice reached the 0.5 trials/minute criteria with the full set of oases, at which point the mice were considered “trained.”

Following training, mice performed the Oasis task under three distinct threat level conditions. For the no threat condition (no robot present), the remaining 19 non-oasis (“regular”) obstacles were added to the arena in the positions shown in Fig. 1a, and mice foraged in this condition for 5 consecutive days. After this, the robot was introduced in a counterbalanced manner: 5 of the mice experienced the high threat robot first (with the air-blast enabled) for 5 consecutive days, followed by 5 consecutive days with the low threat robot (with the air-blast disabled). The remaining 2 mice experienced the opposite order: 5 days with a low threat robot followed by 5 days with a high threat robot. For the hippocampal recording mice there was a single transition session when introducing the robot for the first time (no threat to high threat sessions or no threat to low threat sessions). In the first 20 minutes of these transition sessions the mouse performed the task without the robot, then the robot was introduced and the mouse performed the task for 30 more minutes. All recording sessions otherwise had a duration of ∼45 minutes. Mice in the muscimol experiments (below) did not experience any transition sessions, and ran 30 minute duration sessions.

### Muscimol surgery and injections

Mice in the muscimol experiments (n=8; a separate set of mice than the Neuropixel hippocampal recording mice above) underwent an initial surgery to implant a headplate and place fiducial markers over CA1 (A/P -2.265 mm, M/L ±1.8mm). Once the mice recovered from the surgery they were trained in the Oasis task (as described above), and, once trained, underwent another surgery where bilateral craniotomies were opened over dorsal CA1 and sealed with Kwik-Sil. On injection days, mice were head fixed on a freely-rotating running disk. The Kwik-Sil was removed and a glass micropipette filled with saline (1X filtered phosphate buffered saline—PBS, Fischer Scientific, BP399) or muscimol (0.33mg/mL in 1X filtered PBS, Sigma-Aldrich, M1523) was lowered using a micromanipulator to the brain surface. The pipette was then slowly inserted into the brain to a final depth of 1500 µm and 24 nL of muscimol or saline were injected at a rate of ∼50 nL/minute. After injection, the pipette was left in place for 10 minutes to prevent backflow along the needle tract. The pipette was then slowly removed and the craniotomy was resealed with Kwik-Sil. This process was then repeated in the other hemisphere. After the injections the mouse was placed back in its home cage and allowed to rest for 30 minutes before the behavioral task. These muscimol injection parameters led to silencing of the dorsal hippocampus, with little silencing of overlying cortex or underlying subcortical structures. This was confirmed in separate experiments (not shown) using Neuropixels to record single unit firing across cortex, hippocampus and underlying subcortical structures while muscimol was injected into the hippocampus (as described above).

### Muscimol experiment timeline

Once the mice recovered from the head plate implant surgery they were trained to perform the Oasis task (no robot) in 30 minute sessions until their behavior stabilized (3 consecutive days with a trial count greater than 10 and within ±20% of the mean; this process typically took 4-5 weeks). Once behavior stabilized, bilateral craniotomies were opened over CA1 and the mouse was allowed to recover overnight. Injection experiments began the next day and continued for 6 consecutive days. Over this period, muscimol and saline injections were performed on alternating days. The first injection condition, saline or muscimol, was counterbalanced across mice; no differences in results were observed between the counterbalanced groups (not shown), so the groups were pooled. In all mice, the first two days were no robot sessions, and the last 4 days were in the presence of the air-blasting (high threat) robot (Figure 2a).

### Behavior analysis

Mouse position vs time from the tracking system was preprocessed to remove tracking errors, using custom software to: 1) remove large tracking jumps (greater than 58.75 cm between frames), 2) remove time epochs where trials were initiated by a false mouse detection in the arena prior to the mouse leaving the home box, and, 3) remove times where the robot was mistakenly detected as the mouse. After these erroneous frames were removed, missing mouse positions (up to a tracking gap of 2 seconds) were linearly interpolated, and the 2D mouse position was smoothed using a segmented Kalman smoother to reduce any remaining tracking noise.

The preprocessed mouse position vs time traces were then used to compute several behavioral metrics of task performance. Rewards were logged by the tracking system. To retain only valid reward trials for analysis (infrequently, the experimenter manually aborted trials by remotely triggering a reward), rewards were only included if the mouse was within 10.5 cm of the active oasis when the reward was logged. Rewards per minute was calculated by counting the number of valid rewards divided by the total amount of time the mouse was tracked in the arena (Figure 2d, Supplementary Figure 1a). Fraction of time in the arena was calculated by dividing the total time the mouse was tracked in the arena by the duration of the experiment (Supplementary Figure 1c). Coverage was calculated by binning the arena into 10 x 10 cm spatial bins (masking out the bins that fell within obstacles or outside of the walls), counting the number of bins that the mouse visited at least once, and dividing by the total number of bins (Figures 1i-k, 2f). Distance travelled and speed were calculated by computing the distance between adjacent tracking points, and then summing them to calculate total distance, or dividing them by the time-delta to calculate speed (Figures 1l, 2k-m, Supplementary Figure 1d). Navigation efficiency was calculated by dividing the length of the shortest path between two reward sites (computed using A-star^88^) by the length of the mouse’s actual path between those two sites, then averaging over all site pairs (Figure 2e, Supplementary Figure 1f).

Preprocessed tracking of the mouse and robot positions was used to quantify interactions between the two agents. For analysis, a capture was considered valid if the preprocessed center of mouse position was within a 33 cm radius of the robot’s center position at the time of capture (to filter out rare, erroneous captures triggered by tracking errors in the raw data). The capture rate was then computed as the number of valid captures divided by the amount of time the mouse was tracked in the arena (Figures 1e, 2g). Successful avoidance of the predator was calculated by first defining a robot “encounter,” which began when the mouse entered a 37 cm radius around the robot’s position and ended when mouse exited a radius of 45 cm around the robot’s position. If the mouse exited the encounter without getting captured it was considered a successful avoidance. The avoidance success was then computed as the total number of successful avoidances divided by the total number of encounters (Figures 1f, 2h).

The mouse’s escape response was quantified using valid captures to calculate the distance from the capture location in the 2 seconds immediately following the time of capture (Figures 1g, 2i). To summarize the magnitude of the escape response, we computed the area under the distance curve (AUC) after the capture occurred and averaged per mouse over each robot or injection condition (Figures 1h, 2j). Finally, to test whether the capture response was stronger than expected by chance through random movement of both agents through the arena we used a shuffle procedure. For each shuffle: 1) the position of the robot was randomly (circularly) shifted relative to that of the mouse within each trial by at least 5 seconds, 2) a set of “shuffled captures” was recomputed from the shuffled trials, (capture criteria: the mouse was within 32 cm of the robot, the mouse was visible—a ray from center of robot to center of mouse did not intersect an obstacle or oasis module, with a capture cool-down of 1 s), then, 3) for each shuffled capture, the distance from the capture location was calculated as described above. This procedure was repeated 500 times per mouse, and the shuffle distribution of distance from capture location curves was then averaged per mouse and AUC was computed as described above (Figures 1g,h, 2i,j).

### Place cell analysis

To analyze spatial firing properties of single units, the mouse’s location and spiking over time was first discretized into 5 ms temporal bins. We then binned the arena and home box using ∼5 x 5 cm spatial bins, and, for each spike cluster, counted the number of spikes that occurred when the mouse occupied the bin. We then calculated the occupancy time per bin, discarded bins with occupancy less than 100 ms, and smoothed the spike count map and occupancy map with a 5 cm (1 bin) gaussian kernel. The smoothed maps were then divided to calculate a firing rate map. Maps were constructed only from epochs where the mouse’s velocity was greater than 5 cm/s. Additionally, we eliminated suspected artifacts by removing spikes with high amplitude (>1000 whitened units) and spikes that occurred at the same recording sample on the 30 kHz spike clock.

For this analysis we only considered well-isolated single units, and identified place cells using the following criteria: 1) the true spatial information of the rate map was greater than the 99^th^ percentile of spatial information computed for 500 rate maps calculated by circularly shuffling the spikes relative to the mouse location, 2) the spatial information of the rate map was greater than 0.5 bits/spike, and 3) the split-correlation (reliability) between rate maps computed from the first and second quarters (of the first half) of the recording had a p-value of less than 0.001. To ensure that our place cell selection criteria did not directly influence effects of the robot threat level across sessions (Figure 3i-p), we identified place cells using only the first half of each session, and then report place cell properties using only the second half of each session. For example, while spatial information was used as a criterion for identifying place cells (see above), the spatial information for identifying the place cell came from the first half of sessions, while the reported information in Figure 3j comes only from the second half of sessions. Similarly while reliability was used as a criterion for identifying place cells (see above), the reliability for identifying the place cell came from the first half of sessions (first and second quarters of the session), while the reported reliability in Figure 3i (and split-half reliability in Supplementary Figure 4a,b) comes only from the second half of sessions (third and fourth quarters of the session).

For transition session analysis in Figure 3g where the robot was introduced partway through the session, place cell identification criteria were applied to the first half of the no threat condition only, and the no threat reliability was calculated using the second half of the no threat condition only. For the reliability between no threat and robot conditions, place cells were identified in the no threat condition (as above) and the reliability was calculated between the no robot and robot conditions.

For each place cell, we calculated several metrics quantifying the spatial code. The reliability of the place field over time was estimated by calculating the Pearson correlation between rate maps from the first and second halves of the session (Figure 3i). The spatial information of the rate maps (Figure 3j) was calculated using the following equation^89^:

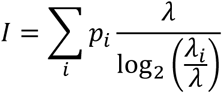

where *p_i_* is the occupancy in bin *i, λ_i_* is the firing rate in bin *i*, and *λ* is the mean firing rate of the rate map.

Place fields were identified by first thresholding the rate map by 20% of its maximum firing rate and extracting connected components that included more than 12 pixels. The extracted fields were then used to calculate the number of fields per cell, the field area, mean in-field rate, peak in-field rate, and out-of-field rate (Figure 3k-p).

### Decoding analysis

We used a memoryless Bayesian decoder^90^ to determine the probability of the mouse’s location in the arena given the spiking of a population of hippocampal neurons. The likelihood of the observed spiking across positions was calculated as:

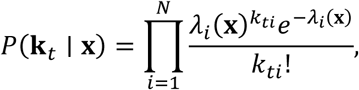

where **k***_t_* = (*k_t1_*, …, *k_tN_*) is the spike-count vector at time *t*, and *λ_i_*(**x**) is the tuning curve spike count of neuron *i* at location **x**. Assuming a uniform prior over position, the posterior probability was calculated by normalizing the likelihood across all spatial bins:

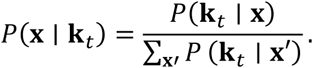

In practice, we performed the calculations in log-space and then exponentiated the result to avoid rounding errors of vanishingly small probabilities in the likelihood term:

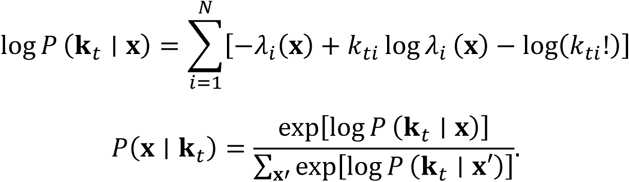

We implemented the Bayes decoder with a sliding window of 80 ms, shifted in 5 ms steps over the duration of each recording^57^. The encoding model (tuning curves contained in *λ_i_*(**x**)) was calculated from smoothed rate maps as described in the previous section, but only from periods where the mouse’s speed was greater than 5 cm/s, with artifactual spikes removed, and with a smoothing kernel of 15 cm. The encoding model included all good units in the recording (not just place cells), based on the waveform criteria outlined above.

### Identification of non-local events

To identify periods where the decoder posterior represented non-local (remote) locations from the mouse’s current position, we quantified the quality of the posterior and determined whether it was non-local, rather than restricting our analysis to electrophysiological events, such as sharp wave ripples or population bursts^17^. To identify epochs of non-local activity, we computed several metrics for every time step in the posterior distribution, inspired by previous work^34,57,58^.

The first metric quantifies the continuity of the posterior over time, which we quantified by calculating the jump distance of the posterior center of mass (COM) across consecutive time bins. The posterior COM was calculated per time step as:

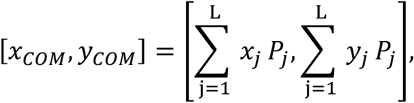

where [*x_j_*, *y_j_*] is the 2D location of bin *j*, *P_j_* is the posterior probability in bin *j*, and *L* is the total number of bins.

The next metric quantified how concentrated the posterior was over space. This was quantified as the distance of each bin from the current posterior COM weighted by the posterior probability per bin:

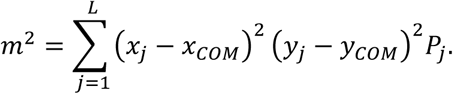

These metrics were quantified for every time step in the posterior distribution, and candidate non-local events were marked if they met the following criteria: 1) the decoding error was greater than 20 cm, 2) the jump-distance of the posterior COM was less than 15 cm across each time step, 3) the posterior spread was less than 15 cm, 4) the population spike rate was not near zero (the z-score of the summed population spiking was greater than -0.5) and 5) the mouse speed was less than 5 cm/s (see criteria and thresholds for an example event in Figure 5a). Time steps where all of these criteria were met were merged if the gap between them was less than 50 ms, and remaining events with total duration of 100 ms or greater were included as non-local events.

Although we chose our non-local event criteria to closely mirror previous work^57,58^, we ran a robustness analysis to determine whether our results in Figure 5 were influenced by these criteria. The criteria we varied were the decoding error threshold (original: 20 cm; tested: 15 cm, 25 cm), the COM jump threshold (original: 15 cm; tested: no COM jump threshold), the posterior spread threshold (original: 15 cm; tested: no spread threshold) and the minimum event duration and merging criteria (original: minimum duration of 100 ms, merged within 50 ms; for testing we did a grid search over minimum durations of 50, 100, 150 ms and merges within 50 and 100 ms). We then repeated the key analyses in Figure 5 (specifically, the analyses and statistical tests in panels d,e,f,h,i,j,k,l) for each set of these 9 non-local event criteria. We found that the large majority of our results were robust to variation in the non-local event criteria (Supplementary Figure 8).

### Non-local event analysis

Non-local events were further analyzed to determine whether non-local representations varied as a function of the robot threat level and mouse-robot distance. Because the occupancy distribution of mouse-robot distance was not uniform (e.g. mice did not spend much time close to or very far from the robot), we adaptively binned the mouse-robot distance to ensure an equal number of observations per bin. First, we restricted our analysis to only include events and behavioral epochs when the mouse was in the arena and the robot was present (low threat and high threat conditions). We then pooled mouse-robot distances across mice and sessions and found 25 mouse-robot distance bins with equal occupancy. Next, for each non-local event we calculated the average mouse-robot distance within its duration, and then assigned each event to an adaptive distance bin. The event count per bin was then summed across sessions and mice and divided by the bin occupancy to compute the non-local event rate (Figure 5k, l, solid lines). To determine a null distribution of non-local event rates over mouse-robot distance we used a shuffle procedure where, for each session, we took the time indices of the true non-local events and circularly shifted them in time relative to the positions of the mouse and robot (minimum shift = 5 s). For each shuffle, we recalculated the mean mouse-robot distance for the shifted events and recalculated the event count per adaptive distance bin. This procedure was repeated 2000 times per session, and the resulting event counts were summed across all sessions and divided by the occupancy per bin to calculate the shuffled non-local event rate (Figure 5k-l, grey 95% confidence intervals and histogram). When splitting the non-local event rates across different behavioral subsets (e.g. individual mice; Supplementary Figure 3), adaptive bins were calculated separately in each split to ensure that differences in the curves were not due to a change in occupancy per distance bin in each split. Otherwise the shuffle procedures were identical to that described above.

To classify whether the contents of individual events primarily occupied the arena or the entrance, we defined a 15 cm radius around the entrance coordinates and created a mask. We then took the posterior distribution over time and arena location for each event, included only high probability bins (posterior probability > 0.05), and summed over time to create a “posterior occupancy” map per event. For each posterior occupancy map, we calculated an entrance index:

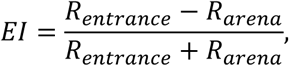

where *R_entrance_* is the normalized visit rate in the entrance (the sum of the posterior occupancy in the entrance, divided by the number of entrance bins and divided by the event duration), and *R_arena_* is the same visit rate but in the arena. When *EI* is above 0, the visit rate was higher in the entrance than the arena and the event was classified as an “entrance event” (Figure 5b left, g-l). Likewise, when *EI* is below 0, the visit rate was higher in the arena than in the entrance and the event was classified as an “arena event” (Figure 5b, right, g-l).

To determine the entropy of the posterior (another measure of spread that is less sensitive to multiple “lobes” of high probability, Supplementary Figure 5b), we calculated the Shannon entropy at each time step of the posterior within a non-local event:

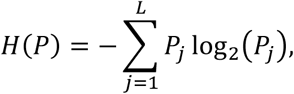

where *P_j_* is the posterior probability in spatial bin *j*, and *L* is the total number of spatial bins.

### Data exclusions

In some recording sessions the Neuropixels 2.0 tether unplugged in the middle of the session. For these sessions we only analyzed the initial part of the session where the tether was plugged in (the latter portions of n=1 session from CA026, and n=11 sessions from CA029 were excluded). Of the 8 mice in the initial Neuropixels-implanted cohort we excluded 1 mouse (CA021) because it experienced a different world that resulted in less spatial coverage (7 oases, a different arrangement of occlusions) and was never exposed to the low threat robot condition. Of the 8 muscimol mice in the initial cohort, 1 was excluded because it continually tried to escape the arena and consistently performed less than 10 trials per session. In a small number of trials there were robot malfunctions, mouse escapes, or other errors: these trials were manually identified and excluded from the analysis.

## Acknowledgements

We thank the following people for feedback on the project and manuscript; Gabbie Wink, German Espinosa, Ayomiposi Adewakun, Yuqi Liu, Selim Chalyshkan, Joshua Chi, Lily Browdy, Sam Griswold. We acknowledge funding from the NIH, NSF, NITMB.

---

**Supplementary Figure 1.**
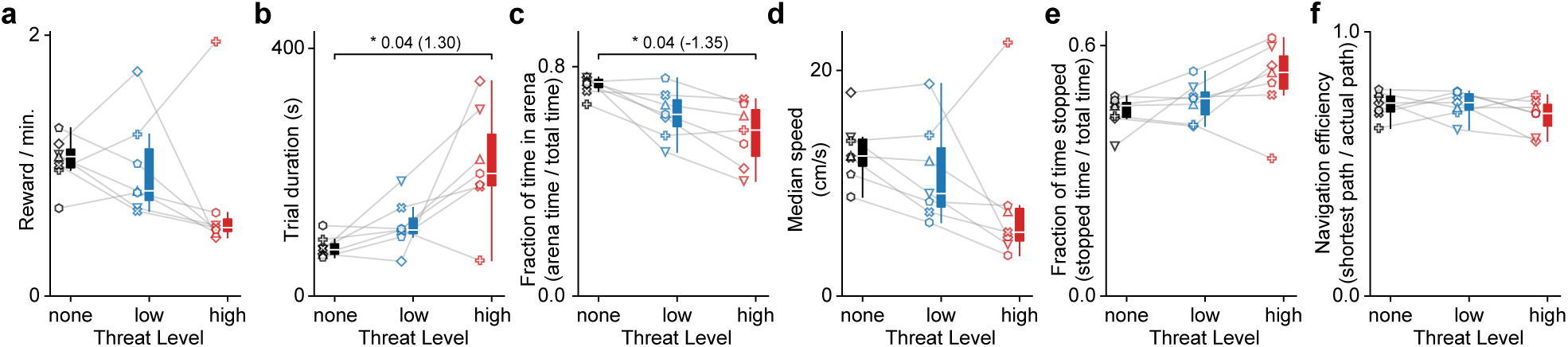
Task performance was moderately degraded in the high threat condition. **a.** Reward rate was not significantly changed by threat level (mean across all sessions for each threat level for each mouse; lines connect each mouse; paired t-tests (n=7 mice); high vs low: t(6)=-1.16, p=0.87; high vs no threat: t(6)=-1.32, p=0.71; low vs no threat: t(6)=-0.36, p=1.00). **b.** Trial duration significantly increased from no threat to high threat (high vs no threat: t(6)=3.44, p=0.04), but no other significant differences across threat level were observed (mean across all sessions for each threat level for each mouse; lines connect each mouse; high vs low: t(6)=2.50, p=0.14; low vs no threat: t(6)=2.18, p=0.22). **c.** Mice spent less time in the arena during high threat compared to no threat (t(6)=-3.57, p=0.04), but no other significant differences across threat level were observed (mean across all sessions for each threat level for each mouse; lines connect each mouse; high vs low: t(6)=-2.90, p=0.08; low vs no threat: t(6)=-2.96, p=0.08). **d-f.** No significant differences across threat level were observed for median speed (**d**; high vs low: t(6)=-1.14, p=0.90; high vs no threat: t(6)=-1.84, p=0.35; low vs no threat: t(6)=-2.19, p=0.21), fraction of time stopped (**e**; high vs low: t(6)=1.86, p=0.34; high vs no threat: t(6)=1.91, p=0.31; low vs no threat: t(6)=1.21, p=0.82), and path efficiency (**f**; Methods; high vs low: t(6)=-1.66, p=0.45; high vs no threat: t(6)=-1.05, p=1.00; low vs no threat: t(6)=0.11, p=1.00). Plot formatting and statistical tests as in Figure 1.

**Supplementary Figure 2.**
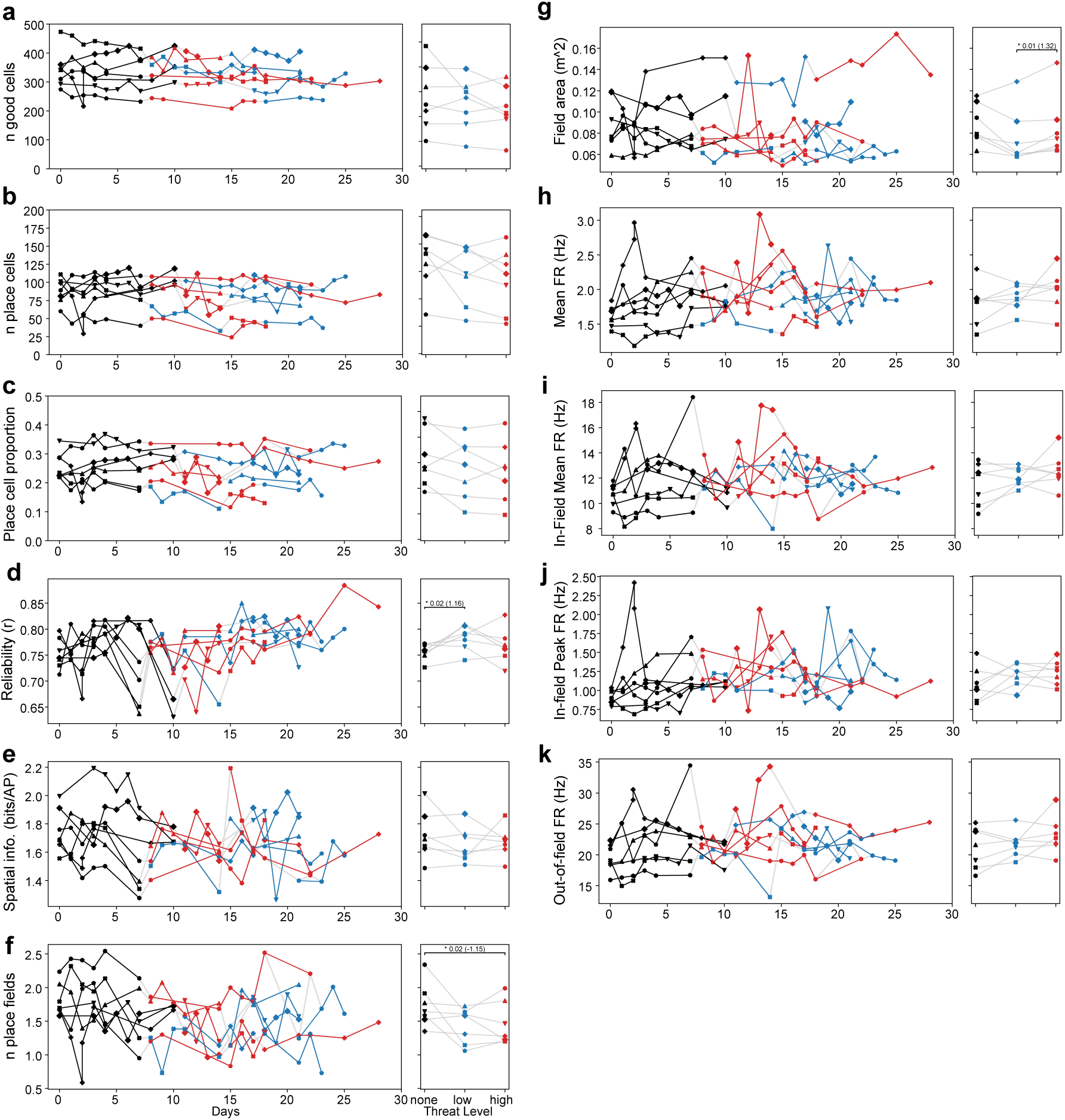
Place cell properties across mice were stable over time and threat level. **a.** Left: Number of simultaneously recorded “good” units over time for each mouse. Marker type indicates mouse (n=7), color indicates threat level. Time is indicated as days from the first no threat session. Right: average number of units across days for each mouse as a function of threat level (grey lines connect each mouse between threat levels). **b-k.** Same formatting as **a**, but for other place cell properties. Statistical results are summarized in Supplementary Table 2. Asterisks and p-values indicate the result of paired t-tests, with effect sizes in parentheses.

**Supplementary Figure 3.**
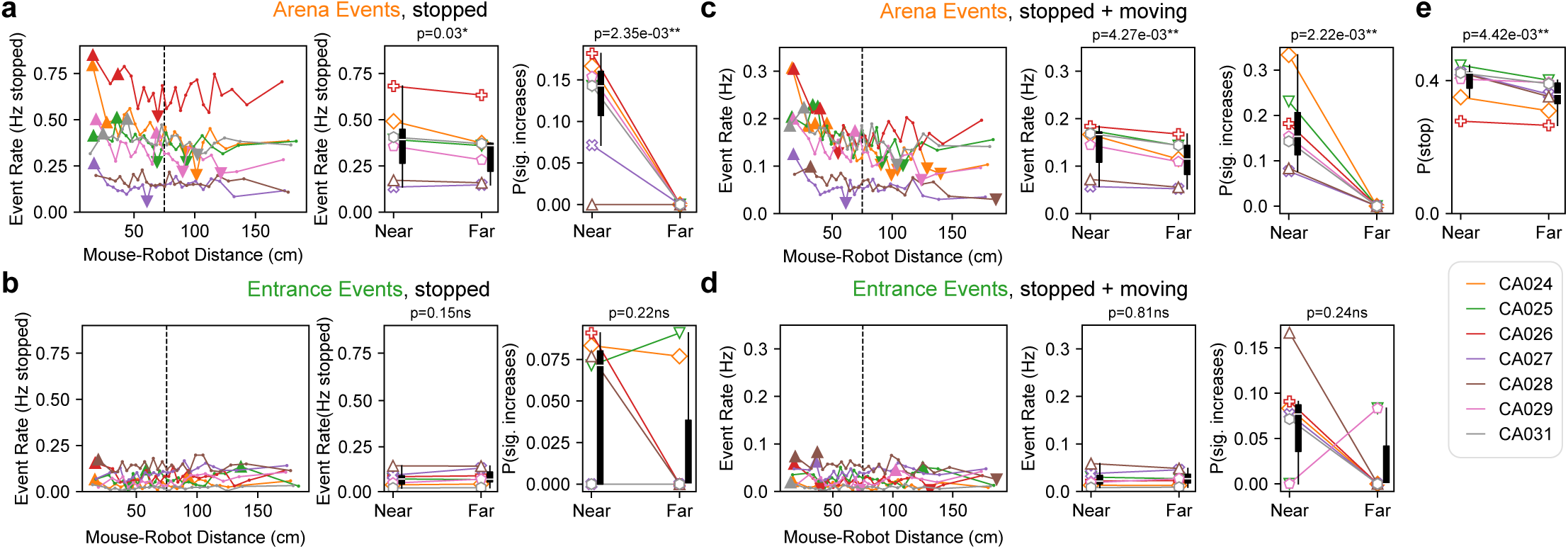
Non-local event rates and stop rates are higher when the robot is nearby. **a.** Arena non-local event rate per time stopped for each mouse (n=7) as a function of mouse-robot distance. Left: Each color indicates a mouse, upward arrows indicate event rates significantly above the 95^th^ percentile of a within mouse shuffle, while downward arrows indicate event rates significantly below the 95^th^ percentile of a within mouse shuffle. The vertical dashed line indicates the threshold for labelling mouse-robot distance bins as near (<75 cm) or far (>75 cm). Middle: event rates per mouse are significantly elevated when the robot is near to the mouse compared to far (paired t-test, t(6)=2.79, p=0.032). Right: the proportion of near bins significantly above shuffle was significantly higher than far bins (t(6)=4.43, p=2.4e-3). **b.** Entrance non-local event rates during stops were not significantly modulated by mouse-robot distance (Event rate: t(6)=-1.65, p=0.15; P(sig. increases): t(6)=0.74, p=0.49). Formatting as in **a**. **c.** Arena non-local event rates over all behavior times (including stopped and moving) significantly increased when the robot was near versus far from the mouse (Event rate: t(6)=4.46, p=0.0040; P(sig. increases): t(6)=4.47, p=0.0040). Formatting as in **a**. **d.** As in **b**, but for entrance non-local event rates over all behavior times (including stopped and moving); event rates not significantly modulated by mouse-robot distance (Event rate: t(6)=-0.25, p=0.81; P(sig. increases): t(6)=1.30, p=0.24). Formatting as in **a**. **e.** Top: The probability of the mouse stopping was significantly greater when the robot was near compared to far (t(6)=4.43, p=0.004). Bottom: color key for mouse identities.

**Supplementary Figure 4.**
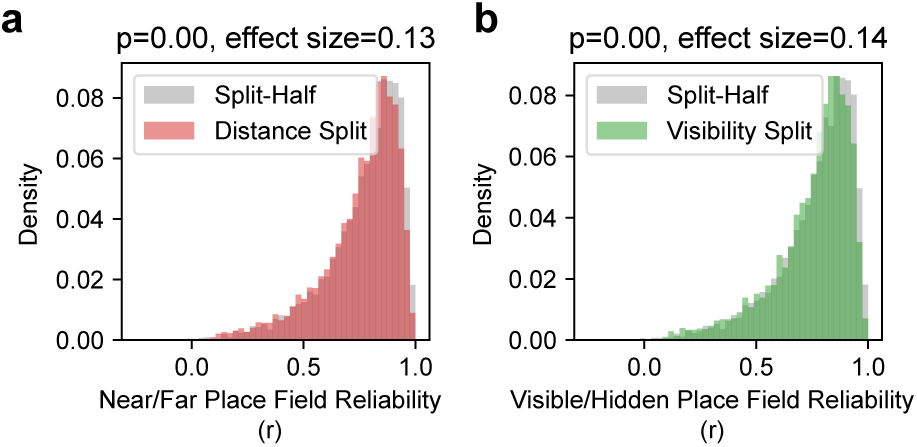
Mouse-robot distance and visibility of the robot predator had only a small effect on place field reliability. **a.** Distribution of place field reliability (split correlation) over all place cells was either a split between the first and last half of the second half of each session (grey distribution; Methods) or a split between when the robot was near (<75 cm) or far (>75 cm) from the mouse (red distribution). There was a small effect with significant decrease in reliability when splitting by mouse-robot distance compared to the session split (Wilcoxon signed-rank test, W=6.90e+6, p=3.49e-18, rank-biserial r=0.13). **b.** same as **a**, but when splitting by whether the robot was visible or hidden from the mouse (green distribution) compared to the split-half reliability (grey). There was a small effect with significant decrease in reliability when splitting by visibility compared to the session split (W=6.79e+6, p=6.47e-20, rank-biserial r=0.14). In both **a** and **b** the effect sizes of the changes in reliability are small given our large number of place cells (distance split n=5643, visibility split n=5620; Cohen’s D < 0.15), so we conclude that place cell reliability is largely resilient to changes in predator distance and visibility.

**Supplementary Figure 5.**
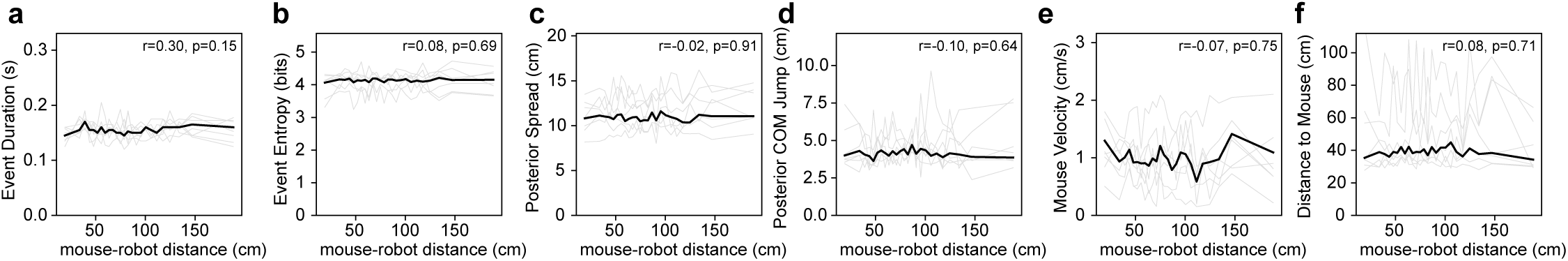
Bayesian decoding properties are unaffected by mouse-robot distance. **a-f.** Average decoding properties of non-local events as a function of mouse-robot distance per mouse (n=7 mice; all robot sessions from all mice included). Light grey lines are individual mice, while the black line is the average across mice. Inset is the Spearman correlation and its p-value. No significant effect of mouse-robot distance was observed for any of the following decoding properties: Event duration (**a**), Event entropy (**b**; a measure of spatial spread, see Methods), posterior spread (**c**), posterior center-of-mass jumps (**d**), mouse velocity (**e**), distance of the event to the mouse’s location (**f**).

**Supplementary Figure 6.**
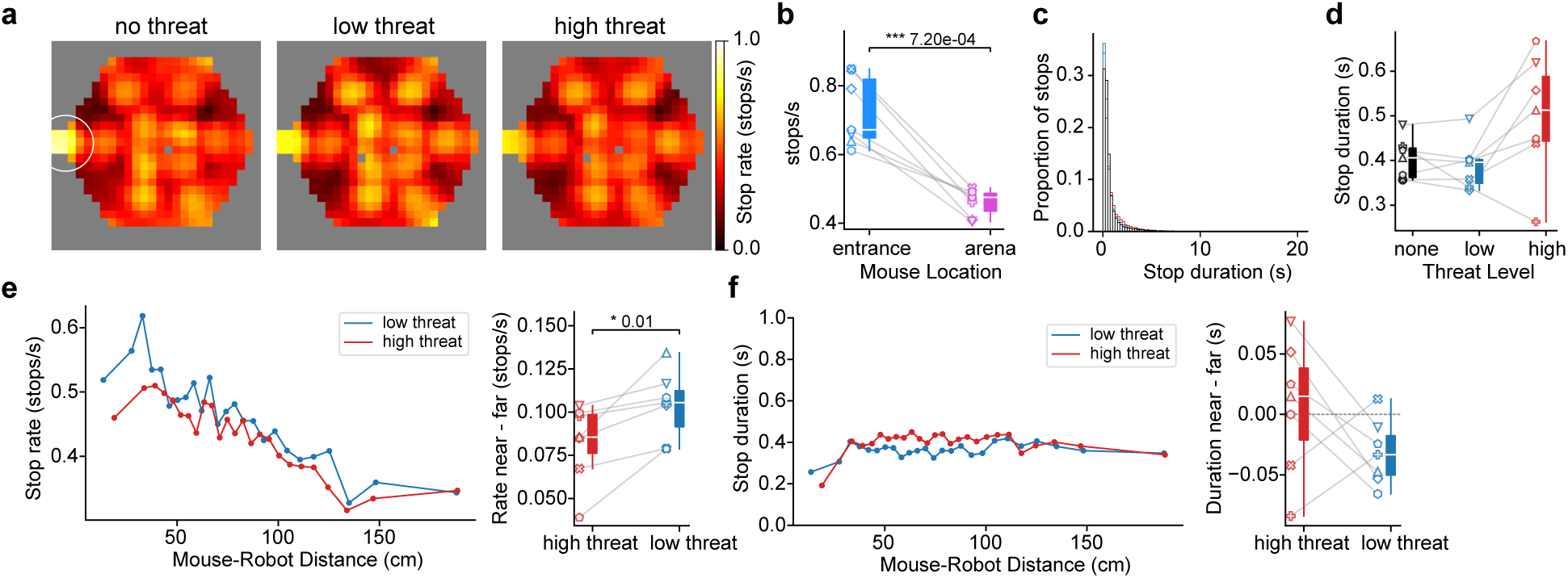
Mice stop more in the entrance and near the robot. **a.** Heat maps of mouse stop rate (number of stops given occupancy per bin; stops/s) in each threat level (all mice included). Bins were 10 x 10 cm and stop rate maps were smoothed with a 10 cm gaussian kernel. The entrance area is outlined in white in the left panel. **b.** Mouse stop rate was significantly higher in the entrance than in the arena (paired t-test, t(6)=-12.7, p=1.45e-5). **c.** Mouse stop duration densities at each threat level (bar color indicates threat level). **d.** No significant changes in mouse stop duration were observed across threat levels (high vs low: t(6)=2.61, p=0.12; high vs no threat: t(6)=1.95, p=0.30; low vs no threat: t(6)=-0.93, p=1.00). **e.** Left: Mouse stop rate as a function of mouse-robot distance (equal occupancy bins, see Methods). Right: change in mouse stop rate near (<75 cm) versus far (>75 cm) from the robot. Note that mouse stop rate was higher when the robot was near (values > 0 stops/s) and this effect was significantly stronger in low threat (t(6)=-3.44, p=0.014). **f.** Mouse stop duration as a function of mouse-robot distance. Formatting as in **e**. There was no significant change in stop duration as a function of threat level (t(6)=1.55, p=0.172).

**Supplementary Figure 7.**
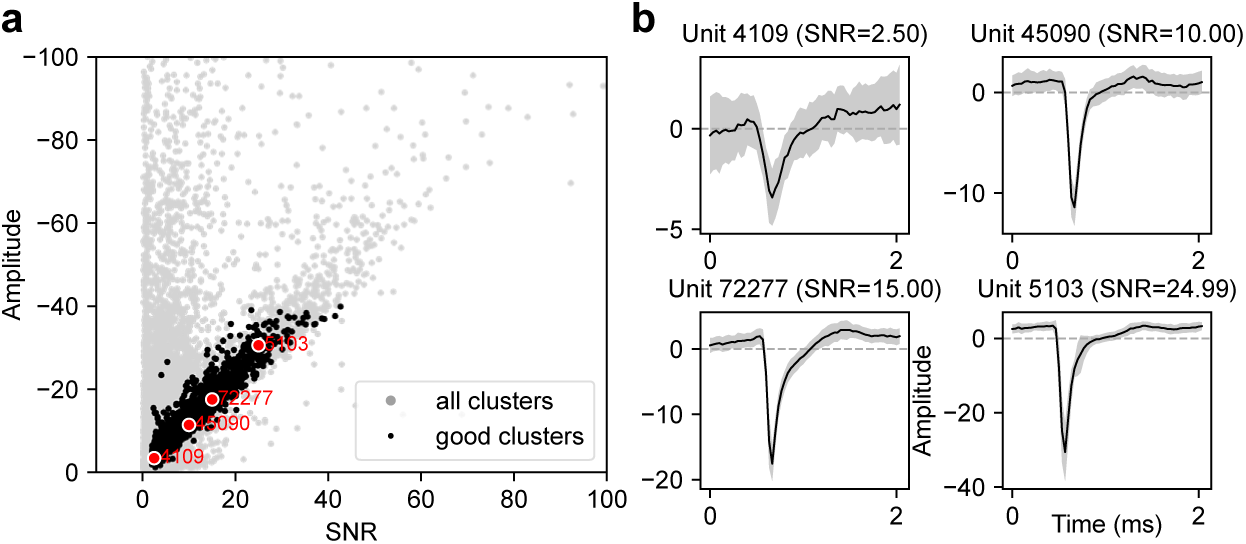
Single unit quality and exclusion criteria. **a.** Signal-to-noise ratio (SNR) against waveform amplitude for all clusters (light grey dots) versus clusters classified as “good” using our spike criteria (black dots, details in the Methods). Note that our selection criteria largely excluded clusters with high amplitude but low SNR, which were likely noise artifacts. The cluster IDs of 4 units spanning the SNR axis are highlighted in red, and their waveforms are plotted in **b**. **b.** Average waveforms±STD of 4 units spanning the SNR range of our “good” units.

**Supplementary Figure 8.**
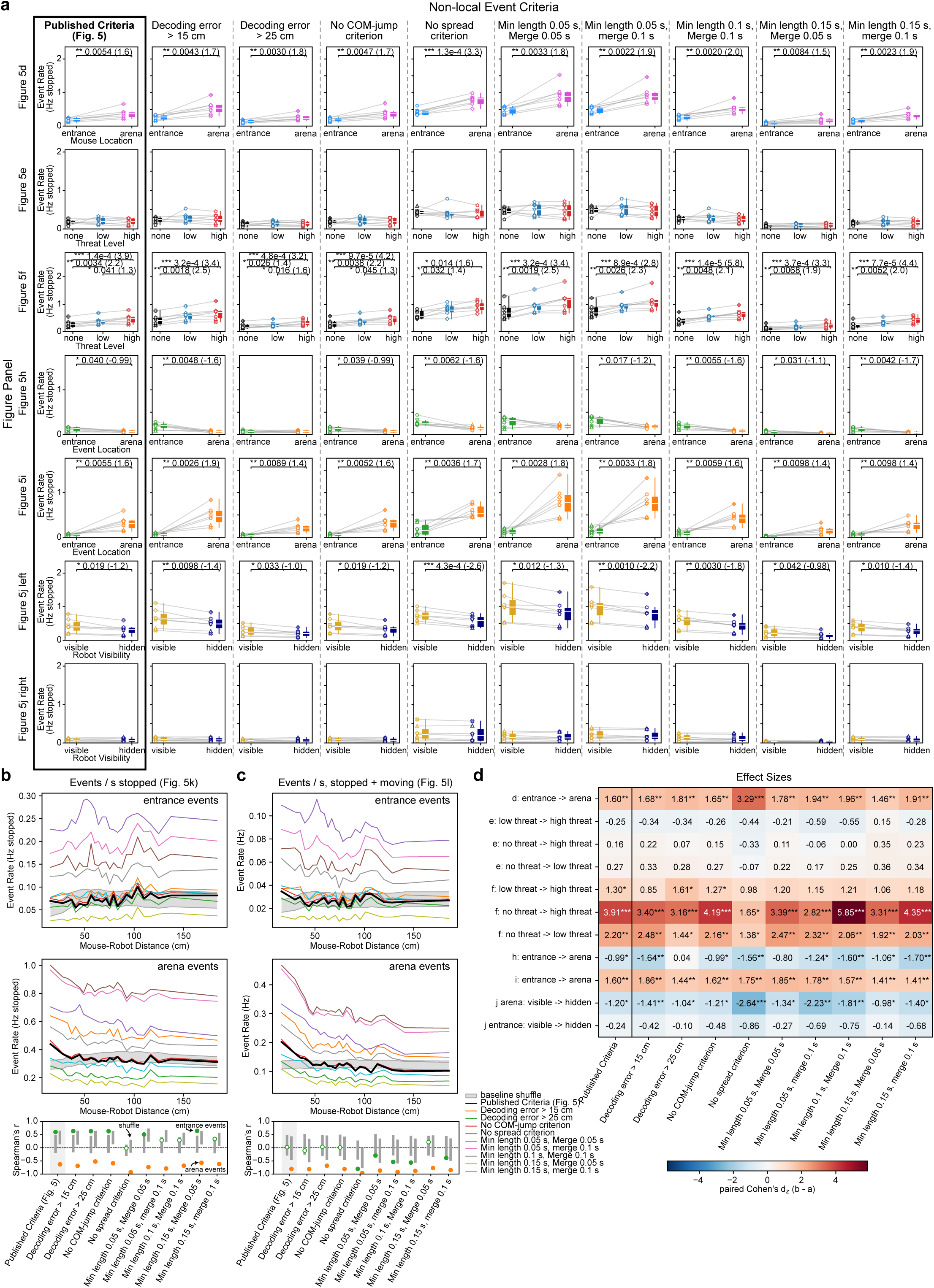
Changes in non-local event rate are robust to non-local event detection criteria. **a.** Non-local event rates during stops for each panel in Figure 5 (rows) with different non-local event criteria (columns). Subplot formatting and condition colors as in Figure 5. The original plots from Figure 5 are outlined with a dark black box. While overall event rates varied across robustness tests, the changes in event rate across the different conditions were overwhelmingly consistent across different non-local event criteria (defined in Methods). **b.** Non-local event rates per time stopped as a function of mouse-robot distance. Top: Colored lines indicate entrance event rate vs mouse-robot distance curves for each set of non-local event parameters (see legend in **c**). Bold black line and the grey distribution is the entrance event rate vs mouse-robot distance curve and its shuffle distribution from Figure 5k. Middle: same as top, but for arena events. Note that in every curve, arena event rate is negatively correlated with mouse-robot distance. Bottom: Orange dots indicate the Spearman correlation of the stopped arena event rate with mouse-robot distance. Green dots indicate the Spearman correlation of the stopped entrance event rate with mouse-robot distance. Dots that are filled indicate significant correlations compared to the shuffle distribution in that condition (i.e. outside of the 95^th^ percentile of the shuffle, indicated as the light grey vertical bars paired with each dot), while dots that are open are not significantly outside of the shuffle distribution (ie. inside the 95^th^ percentile). Note that all correlations between arena event rate and mouse-robot distance were significantly negatively correlated, regardless of how the non-local events were selected. **c.** Non-local event rates per all time points (stopped and moving) as a function of mouse robot distance. Formatting and panel layouts are identical to those in **b**. Note that every arena event-rate curve is negatively correlated with mouse-robot distance (middle panel), and all of these negative correlations were significant compared to shuffled curves (bottom). **d.** Summary of the effect sizes observed across robustness tests for the statistical comparisons in **a**. Each row corresponds to a different test (the row label indicates the corresponding panel in Figure 5 and the two conditions being compared). Each column corresponds to a different set of non-local event extraction parameters, with the first column (outlined in black) corresponding to the non-local event criteria used in Figure 5. The number in each cell is the effect size (Cohen’s d_z_), and the asterisks indicate the significance level of Bonferroni-corrected p-values for that test: *= p<0.05, **=p<0.01, ***=p<0.001. The color of each cell is proportional to the effect size, with dark red values indicating large, positive effect sizes (condition b >> a), dark blue values indicating large, negative effect sizes (condition a << b), and values close to white indicating weak effect sizes (condition a ∼= b). Note that across most comparisons, rows tended to have effect sizes in a consistent direction and magnitude. For example, the row corresponding to Figure 5f, no threat vs high threat consistently had large, positive effect sizes and significant test results, verifying that event rate significantly increased from the no robot to high threat robot condition across all of our robustness tests. More generally, effect sizes and significance tests were highly consistent across rows (evidenced by the bands visible when looking at the table), indicating that our results were robust to the parameters used to extract non-local events.

**Supplementary Table 1.** Detailed statistical results from Figure 3. Threat levels are abbreviated as NT (no threat), LT (low threat), HT (high threat). Statistical tests used were Kruskall-Wallace (KW) tests and Mann-Whitney U (MWU) tests for post-hoc comparisons. For post-hoc tests, all reported p-values are Bonferroni corrected for multiple comparisons. Effect size for KW tests is reported as the eta-squared value, while for MWU tests it is rank-biserial correlation (r_g_).

| **Figure** | **Median (IQR), n** | **Comparison** | **Statistic / Effect size** | **p-value** |
|---|---|---|---|---|
| 3i – Reliability | NT: 0.806 (0.680–0.888), n=3949; LT: 0.834 (0.713–0.905), n=2496; HT: 0.811 (0.700–0.888), n=2605 | Omnibus (KW) | H(2) = 52.2; ε<sup>2</sup> = 0.00554 | 4.74×10<sup>−12</sup> |
|  |  | NT vs LT (MWU) | U = 4.41×10<sup>6</sup>; r<sub>g</sub> = −0.105 | 3.84×10<sup>−12</sup> |
|  |  | NT vs HT (MWU) | U = 5.00×10<sup>6</sup>; r<sub>g</sub> = −0.0278 | 0.169 |
|  |  | LT vs HT (MWU) | U = 3.51×10<sup>6</sup>; r<sub>g</sub> = 0.0796 | 2.58×10<sup>−6</sup> |
| 3j – Spatial information | NT: 1.55 (0.964–2.31), n=3949; LT: 1.51 (0.954–2.20), n=2496; HT: 1.47 (0.893–2.14), n=2605 | Omnibus (KW) | H(2) = 13.7; ε<sup>2</sup> = 0.00129 | 0.001 |
|  |  | NT vs LT (MWU) | U = 5.07×10<sup>6</sup>; r<sub>g</sub> = 0.0285 | 0.160 |
|  |  | NT vs HT (MWU) | U = 5.42×10<sup>6</sup>; r<sub>g</sub> = 0.0532 | 7.96×10<sup>−4</sup> |
|  |  | LT vs HT (MWU) | U = 3.33×10<sup>6</sup>; r<sub>g</sub> = 0.0256 | 0.339 |
| 3k – Number of fields | NT: 1 (1–2), n=3949; LT: 1 (1–2), n=2496; HT: 1 (1–2), n=2605 | Omnibus (KW) | H(2) = 70.5; ε<sup>2</sup> = 0.00757 | 5.00×10<sup>−16</sup> |
|  |  | NT vs LT (MWU) | U = 5.49×10<sup>6</sup>; r<sub>g</sub> = 0.114 | 2.37×10<sup>−15</sup> |
|  |  | NT vs HT (MWU) | U = 5.52×10<sup>6</sup>; r<sub>g</sub> = 0.0735 | 4.16×10<sup>−7</sup> |
|  |  | LT vs HT (MWU) | U = 3.12×10<sup>6</sup>; r<sub>g</sub> = −0.0413 | 0.022 |
| 3l – Mean field area | NT: 0.0712 (0.0506–0.108), n=3436; LT: 0.0641 (0.0461–0.0948), n=2037; HT: 0.0692 (0.0494–0.105), n=2187 | Omnibus (KW) | H(2) = 48.3; ε<sup>2</sup> = 0.00604 | 3.27×10<sup>−11</sup> |
|  |  | NT vs LT (MWU) | U = 3.89×10<sup>6</sup>; r<sub>g</sub> = 0.111 | 1.87×10<sup>−11</sup> |
|  |  | NT vs HT (MWU) | U = 3.86×10<sup>6</sup>; r<sub>g</sub> = 0.0268 | 0.268 |
|  |  | LT vs HT (MWU) | U = 2.04×10<sup>6</sup>; r<sub>g</sub> = −0.0843 | 6.34×10<sup>−6</sup> |
| 3m – Mean firing rate | NT: 1.30 (0.589–2.57), n=3949; LT: 1.38 (0.599–2.64), n=2496; HT: 1.50 (0.688–2.77), n=2605 | Omnibus (KW) | H(2) = 20.2; ε<sup>2</sup> = 0.00201 | 4.09×10<sup>−5</sup> |
|  |  | NT vs LT (MWU) | U = 4.82×10<sup>6</sup>; r<sub>g</sub> = −0.0227 | 0.375 |
|  |  | NT vs HT (MWU) | U = 4.81×10<sup>6</sup>; r<sub>g</sub> = −0.0656 | 2.03×10<sup>−5</sup> |
|  |  | LT vs HT (MWU) | U = 3.11×10<sup>6</sup>; r<sub>g</sub> = −0.0423 | 0.027 |
| 3n – Within-field mean rate | NT: 9.97 (5.61–15.0), n=3436; LT: 10.8 (6.00–16.5), n=2037; HT: 10.6 (6.24–16.1), n=2187 | Omnibus (KW) | H(2) = 20.7; ε<sup>2</sup> = 0.00244 | 3.24×10<sup>−5</sup> |
|  |  | NT vs LT (MWU) | U = 3.27×10<sup>6</sup>; r<sub>g</sub> = −0.0643 | 2.07×10<sup>−4</sup> |
|  |  | NT vs HT (MWU) | U = 3.55×10<sup>6</sup>; r<sub>g</sub> = −0.0560 | 0.001 |
|  |  | LT vs HT (MWU) | U = 2.25×10<sup>6</sup>; r<sub>g</sub> = 0.00908 | 1.000 |
| 3o – Mean field peak rate | NT: 17.9 (10.2–27.4), n=3436; LT: 19.2 (10.7–30.1), n=2037; HT: 19.1 (11.3–29.0), n=2187 | Omnibus (KW) | H(2) = 15.7; ε<sup>2</sup> = 0.00179 | 3.87×10<sup>−4</sup> |
|  |  | NT vs LT (MWU) | U = 3.32×10<sup>6</sup>; r<sub>g</sub> = −0.0519 | 0.004 |
|  |  | NT vs HT (MWU) | U = 3.56×10<sup>6</sup>; r<sub>g</sub> = −0.0532 | 0.002 |
|  |  | LT vs HT (MWU) | U = 2.23×10<sup>6</sup>; r<sub>g</sub> = −0.000559 | 1.000 |
| 3p – Out-of-field mean rate | NT: 0.759 (0.337–1.41), n=3436; LT: 0.828 (0.378–1.58), n=2037; HT: 0.883 (0.416–1.65), n=2187 | Omnibus (KW) | H(2) = 34.8; ε<sup>2</sup> = 0.00429 | 2.75×10<sup>−8</sup> |
|  |  | NT vs LT (MWU) | U = 3.32×10<sup>6</sup>; r<sub>g</sub> = −0.0526 | 0.003 |
|  |  | NT vs HT (MWU) | U = 3.41×10<sup>6</sup>; r<sub>g</sub> = −0.0916 | 1.96×10<sup>−8</sup> |
|  |  | LT vs HT (MWU) | U = 2.14×10<sup>6</sup>; r<sub>g</sub> = −0.0381 | 0.097 |

**Supplementary Table 2.** Detailed statistical results from Supplementary Figure 2. Threat levels are abbreviated as NT (no threat), LT (low threat), HT (high threat). Statistical tests used paired t-tests with uncorrected p-values. Effect size is d_z (Cohen’s D using standardized differences for paired observations).

| **Figure** | **Mean ± SD, n** | **Comparison** | **Statistic / Effect size** | **p-value** |
|---|---|---|---|---|
| S2a – Good units | HT: 314 ± 48.2, n=7; LT: 325 ± 52.0, n=7; NT: 339 ± 66.1, n=7 | HT vs LT | t(6) = -1.10; d_z = -0.417 | 0.312 |
|  |  | HT vs NT | t(6) = -1.25; d_z = -0.472 | 0.258 |
|  |  | LT vs NT | t(6) = -0.968; d_z = -0.366 | 0.371 |
| S2b – Place cells | HT: 74.0 ± 23.4, n=7; LT: 77.5 ± 21.6, n=7; NT: 87.4 ± 20.1, n=7 | HT vs LT | t(6) = -0.805; d_z = -0.304 | 0.452 |
|  |  | HT vs NT | t(6) = -1.70; d_z = -0.643 | 0.140 |
|  |  | LT vs NT | t(6) = -1.53; d_z = -0.579 | 0.177 |
| S2c – Place cell proportion | HT: 0.233 ± 0.0602, n=7; LT: 0.238 ± 0.0582, n=7; NT: 0.259 ± 0.0551, n=7 | HT vs LT | t(6) = -0.637; d_z = -0.241 | 0.548 |
|  |  | HT vs NT | t(6) = -1.45; d_z = -0.548 | 0.197 |
|  |  | LT vs NT | t(6) = -1.57; d_z = -0.594 | 0.167 |
| S2d – Reliability | HT: 0.768 ± 0.0329, n=7; LT: 0.783 ± 0.0240, n=7; NT: 0.757 ± 0.0159, n=7 | HT vs LT | t(6) = -1.29; d_z = -0.487 | 0.245 |
|  |  | HT vs NT | t(6) = 0.765; d_z = 0.289 | 0.473 |
|  |  | LT vs NT | t(6) = 3.07; d_z = 1.16 | 0.022 |
| S2e – Spatial information | HT: 1.67 ± 0.108, n=7; LT: 1.65 ± 0.124, n=7; NT: 1.72 ± 0.170, n=7 | HT vs LT | t(6) = 0.363; d_z = 0.137 | 0.729 |
|  |  | HT vs NT | t(6) = -0.717; d_z = -0.271 | 0.500 |
|  |  | LT vs NT | t(6) = -1.42; d_z = -0.538 | 0.204 |
| S2f – Number of fields | HT: 1.45 ± 0.321, n=7; LT: 1.44 ± 0.263, n=7; NT: 1.73 ± 0.322, n=7 | HT vs LT | t(6) = 0.184; d_z = 0.0697 | 0.860 |
|  |  | HT vs NT | t(6) = -3.03; d_z = -1.15 | 0.023 |
|  |  | LT vs NT | t(6) = -2.20; d_z = -0.830 | 0.070 |
| S2g – Mean field area | HT: 0.0844 ± 0.0291, n=7; LT: 0.0753 ± 0.0262, n=7; NT: 0.0878 ± 0.0192, n=7 | HT vs LT | t(6) = 3.48; d_z = 1.32 | 0.013 |
|  |  | HT vs NT | t(6) = -0.538; d_z = -0.203 | 0.610 |
|  |  | LT vs NT | t(6) = -2.24; d_z = -0.845 | 0.067 |
| S2h – Mean firing rate | HT: 1.99 ± 0.290, n=7; LT: 1.88 ± 0.181, n=7; NT: 1.79 ± 0.303, n=7 | HT vs LT | t(6) = 1.14; d_z = 0.431 | 0.298 |
|  |  | HT vs NT | t(6) = 1.87; d_z = 0.707 | 0.110 |
|  |  | LT vs NT | t(6) = 1.22; d_z = 0.461 | 0.269 |
| S2i – Within-field mean rate | HT: 12.6 ± 1.39, n=7; LT: 12.1 ± 0.768, n=7; NT: 11.6 ± 1.67, n=7 | HT vs LT | t(6) = 0.885; d_z = 0.335 | 0.410 |
|  |  | HT vs NT | t(6) = 1.86; d_z = 0.705 | 0.112 |
|  |  | LT vs NT | t(6) = 1.23; d_z = 0.464 | 0.265 |
| S2j – Mean field peak rate | HT: 23.2 ± 3.05, n=7; LT: 21.8 ± 2.13, n=7; NT: 21.2 ± 3.34, n=7 | HT vs LT | t(6) = 1.24; d_z = 0.468 | 0.262 |
|  |  | HT vs NT | t(6) = 2.22; d_z = 0.839 | 0.068 |
|  |  | LT vs NT | t(6) = 0.838; d_z = 0.317 | 0.434 |
| S2k – Out-of-field mean rate | HT: 1.24 ± 0.159, n=7; LT: 1.20 ± 0.152, n=7; NT: 1.08 ± 0.229, n=7 | HT vs LT | t(6) = 0.386; d_z = 0.146 | 0.713 |
|  |  | HT vs NT | t(6) = 1.33; d_z = 0.502 | 0.232 |
|  |  | LT vs NT | t(6) = 1.29; d_z = 0.486 | 0.246 |

## Notes

### Competing Interest Statement

The authors have declared no competing interest.

### Summary of Updates

Location of figures on page updated to allow space for BioRxiv header.

